# EagleC2 enables genome-wide detection of subkilobase structural variations from chromatin interaction data

**DOI:** 10.64898/2026.12.28.777212

**Authors:** Feiyang Xue, Detong Shi, Yunxia Liu, Linghan Jiang, Fuming Lai, Xiaotao Wang

## Abstract

Chromatin interaction assays are promising approaches for detecting structural variations (SVs), but comprehensive identification of SVs from these data remains challenging. Here, we present EagleC2, a framework combining a lightweight fully convolutional network and ensemble learning for efficient genome-wide SV detection at bin sizes as small as 10 bp. Using EagleC2, we assess how assay choice and sequencing depth affect SV detection across resolutions. We show that EagleC2 recognizes complex SVs and achieves substantially higher precision and recall than existing Hi-C-based methods. Using intact Hi-C data from karyotypically normal cells, EagleC2 detects germline SVs involving fragments as short as approximately 100 bp. EagleC2 also identifies additional SVs missed by whole-genome sequencing callers, particularly in repetitive regions. Applied to glioblastoma single-cell Hi-C, EagleC2 reveals SV-defined subpopulations and treatment-associated changes in cell composition and extrachromosomal DNA (ecDNA) profiles. Together, EagleC2 provides a general and scalable framework for comprehensive SV detection and extends the SV detection capabilities of chromatin interaction assays to subkilobase scales.

## Introduction

Structural variations (SVs), including deletions, duplications, inversions, and translocations, are an important source of human genetic diversity and contribute to inherited disorders and cancer^1^. SVs can alter gene dosage, disrupt coding sequences, and generate gene fusions. Furthermore, SVs can reposition distal enhancers or silencers near genes and alter gene expression through enhancer or silencer hijacking^2–5^. The discovery and characterization of SVs have greatly advanced our understanding of human disease and informed molecular diagnosis and targeted therapy^6, 7^.

Whole-genome sequencing (WGS) is widely used to identify SVs. Short-read sequencing has enabled large-scale surveys of human SVs^8^, while long-read sequencing and haplotype-resolved assemblies have substantially improved their detection and sequence-level characterization^9, 10^. However, some SVs remain difficult to detect and characterize, particularly in repetitive regions and loci containing complex rearrangements^10, 11^. Integrating complementary genomic technologies can therefore improve SV discovery and help resolve the structures of rearranged regions^12, 13^.

Hi-C, a technique originally developed to study three-dimensional (3D) genome organization, has also emerged as a promising approach for detecting SVs^14, 15^. In Hi-C experiments, physically proximal DNA fragments are ligated and sequenced, generating contact maps that represent interaction frequencies between genomic regions^16, 17^. SVs can bring distant regions together, producing abnormal interaction blocks when the reads are mapped to the reference genome. The patterns and orientations of these blocks provide information about SV types and breakpoint locations, enabling genome-wide SV detection. Because the interaction signals extend into regions flanking the breakpoints, Hi-C can reveal rearrangements even when the breakpoint junctions themselves are difficult to map^15^. Several computational methods have been developed to detect SVs from Hi-C data, including HiCtrans^18^, Hi-C Breakfinder^12^, HiNT-TL^19^, HiSV^20^, HiDENSEC^21^, and HiSVision^22^. Early applications of Hi-C for SV detection mainly focused on inter-chromosomal translocations and intra-chromosomal SVs larger than 1 Mb. In our previous work, we developed EagleC, which frames this task as an image classification problem and extends Hi-C-based SV detection to sub-megabase scales^23^.

However, comprehensive detection of SVs from chromatin interaction data remains challenging. First, complex SVs and closely spaced rearrangements can generate overlapping or non-canonical contact patterns that are missed by existing methods (Fig. 1a). Second, EagleC and other existing methods generally initiate SV detection at one or a few selected resolutions. These methods either identify candidate SVs in coarse contact maps at 100-kb or 1-Mb resolutions and subsequently refine their breakpoint locations^12, 19^, or directly analyze contact maps at finer, computationally tractable resolutions, such as 5-50 kb^18, 20–23^. However, SV-associated contact patterns are strongly resolution dependent. Some SVs produce recognizable patterns only at coarse resolutions, whereas others become apparent only at 1-kb or even subkilobase resolutions (Figs. 1d-f). Therefore, comprehensive SV detection requires methods that can recognize complex contact patterns and efficiently scan the genome across a broad range of resolutions.

**Figure 1.**
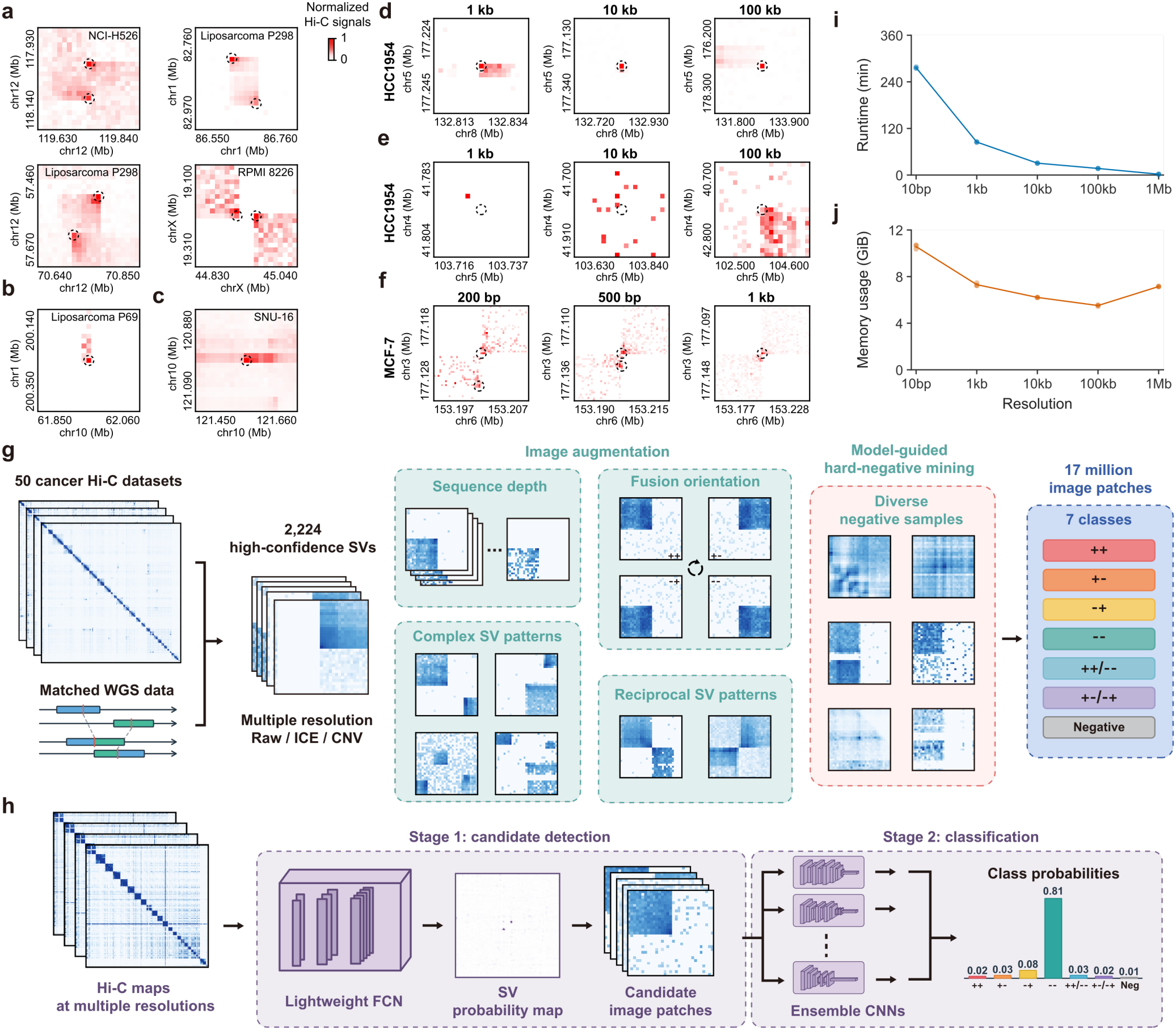
EagleC2 enables genome-wide scanning for SVs with diverse contact patterns at resolutions as fine as 10 bp. **a–f**, Hi-C contact maps illustrating the diversity and resolution dependence of SV signals. Black dashed circles mark SV breakpoint positions. **a**, Examples of clustered or overlapping interaction blocks near closely spaced breakpoints. **b**, An SV-associated signal that appears as a narrow stripe extending from the breakpoint. **c**, An SV breakpoint located within a broader interaction block. **d**, An SV whose interaction pattern is recognizable at 1 kb and indistinguishable from the background at 10 and 100 kb. **e**, An SV whose interaction pattern is indistinguishable from the background at 1 and 10 kb and becomes recognizable at 100 kb. **f**, Two nearby SVs resolved separately at 200 bp, with a combined signal resembling a single reciprocal rearrangement at 1 kb and coarser resolutions. **g,** Generation of training images from 2,224 high-confidence SVs curated using 50 cancer Hi-C datasets with matched whole-genome sequencing (WGS) data. The original image patches are downsampled to simulate lower sequencing depths, flipped or rotated to represent different fusion orientations, and combined to generate complex and reciprocal SV contact patterns. Model-guided hard-negative mining adds non-SV patches that resemble SV signals to the training set. **h**, Two-stage workflow of EagleC2. A lightweight fully convolutional network (FCN) scans Hi-C maps at each resolution and nominates candidate breakpoint positions. An ensemble of convolutional neural networks (CNNs) evaluates patches centered on those positions and assigns probabilities to six SV fusion classes and one negative class. **i–j**, Runtime and peak memory usage, respectively, for EagleC2 genome-wide scans at resolutions from 10 bp to 1 Mb using an intact Hi-C dataset with approximately 2 billion valid contact pairs.

These resolution limitations are particularly relevant to germline SV detection in karyotypically normal cells. Although chromosome-wide contact maps from these cells may lack prominent abnormal interaction blocks^12^, long-read sequencing and pedigree-based validation have identified more than 24,000 germline SVs in NA12878, including numerous subkilobase insertions and deletions^24^. Such small variants can be obscured at the resolutions commonly used for Hi-C-based SV detection, leaving the potential of chromatin interaction data for germline SV discovery largely unexplored. Advances in chromatin interaction assays, including Micro-C and intact Hi-C, have enabled the generation of contact matrices with bin sizes as small as 10 bp^25–27^. However, the number of possible pixel positions increases with the square of the number of genomic bins, reaching quadrillions across the human genome at 50-bp or finer resolutions. To our knowledge, no existing Hi-C-based SV detection method can perform genome-wide scanning at these resolutions within practical runtimes.

To address these challenges, we developed EagleC2, a framework for efficient SV detection across multiple resolutions. EagleC2 combines a lightweight fully convolutional network (FCN) for rapid identification of candidate regions with ensemble classification designed to recognize and classify diverse SV-associated contact patterns, including those generated by complex SVs. This design enables genome-wide scanning at bin sizes as small as 10 bp. Using EagleC2, we systematically evaluated multiple chromatin interaction assays, including in situ Hi-C^17^, Micro-C^25, 26^, intact Hi-C^27^, and ChIA-PET^28, 29^, to assess how assay choice and sequencing depth affect SV detection across resolutions. Across benchmarks, EagleC2 recognized complex SVs with non-canonical contact patterns and achieved substantially higher precision and recall than existing methods. We also identified additional SVs missed by WGS callers and found that their breakpoints were enriched for simple repeats and satellite sequences. Using GM12878 intact Hi-C data, we detected germline SVs involving subkilobase fragments. Finally, we applied EagleC2 to glioblastoma single-cell Hi-C data and identified SV-defined cellular subpopulations and treatment-associated changes in tumor composition.

## Results

### SV contact patterns are diverse and resolution dependent

When a rearrangement brings two distant loci into proximity, it can generate an enrichment of chromatin contacts between regions flanking the breakpoints, producing an abnormal interaction block when reads are mapped to the reference genome (Supplementary Fig. 1)^12, 23^. The position and orientation of this block reflect the configuration of the fused fragments. For example, a fusion between the 3’ end of one fragment and the 5’ end of another produces an interaction block in the upper-right quadrant of a submatrix centered on the breakpoints, whereas other fusion orientations generate signals in different quadrants. Reciprocal rearrangements often produce paired interaction blocks in opposite quadrants. These characteristic patterns form the basis for identifying SVs from Hi-C maps.

However, we observed that SV-associated contact patterns are not always represented by isolated interaction blocks. In regions containing multiple nearby breakpoints, several abnormal interaction blocks can cluster or overlap within a small genomic window, producing complex patterns that obscure the signals associated with individual rearrangements (Fig. 1a). In other cases, SV-associated signals can appear as narrow stripes extending from the breakpoints (Fig. 1b), or the breakpoints can lie within or near the edges of broader interaction blocks (Fig. 1c).

Furthermore, existing methods generally initiate SV detection in contact maps at selected resolutions, typically ranging from 5 kb to 1 Mb^12, 18–23^. We found, however, that the visibility of SV signals was strongly resolution dependent. Some SVs were recognizable across a wide range of resolutions, whereas others were apparent only at specific scales (Figs. 1d-f and Supplementary Fig. 2). For example, the SV shown in Fig. 1d was clearly visible at 1-kb resolution but became indistinguishable from the background at 10 kb. Conversely, the SV shown in Fig. 1e lacked recognizable interaction patterns at 1-kb and 10-kb resolutions but became evident at 100 kb, where contacts were aggregated across larger bins. Resolution also affected the interpretation of closely spaced rearrangements. In Fig. 1f, two SVs could be resolved separately at 200-bp resolution, but their signals progressively merged at coarser resolutions. At 1-kb and coarser resolutions, the resulting pattern resembled that of a single reciprocal rearrangement.

Together, these observations highlight the need for both models capable of recognizing diverse SV-associated contact patterns and genome-wide scanning across multiple resolutions. However, such scanning poses a substantial computational challenge. For example, at 50-bp resolution, a contact matrix spanning the human genome contains more than 3 quadrillion possible pixel positions, making direct genome-wide scanning impractical with existing approaches.

### EagleC2 enables genome-wide SV scanning at resolutions as fine as 10 bp

To train EagleC2 to recognize diverse SV-associated contact patterns, we constructed a comprehensive training dataset from 50 cancer Hi-C datasets with matched WGS data, including both cell lines and patient samples (Methods; Supplementary Data 1 and Fig. 1g). Starting from a manually curated set of 2,224 high-confidence SVs (Supplementary Data 2), we extracted image patches across multiple resolutions and normalization methods. We augmented these patches to represent variation in sequencing depth and fusion orientation, as well as complex and reciprocal SV contact patterns. We also collected diverse negative samples, including challenging non-SV patterns identified through model-guided hard-negative mining in both normal and cancer Hi-C datasets. The final training dataset comprised over 17 million image patches spanning a broad range of SV-associated and background contact patterns.

EagleC2 uses a two-stage deep-learning framework for efficient genome-wide SV detection across multiple resolutions (Methods; Fig. 1h). In the first stage, a lightweight FCN identifies candidate SV regions through genome-wide dense prediction. Whereas the original EagleC independently evaluates a submatrix centered on each pixel, the FCN generates predictions for multiple pixels within a large Hi-C submatrix in a single forward pass, substantially reducing redundant convolutional computations. The FCN prioritizes sensitivity over specificity. In the second stage, an ensemble of convolutional neural networks (CNNs) evaluates the candidate pixels to distinguish SV breakpoints from background signals and classify their fusion orientations. The ensemble combines models with different architectures to capture interaction patterns at multiple spatial scales, allowing EagleC2 to accommodate variation in signal size and shape across resolutions.

We first compared the EagleC2 and EagleC ensemble models using the same independent test dataset. This dataset comprised 280,343 image patches, including 26,129 images centered on known SV breakpoints with different fusion orientations and 254,214 negative images. None of these images were used to train either ensemble. We observed that EagleC correctly classified approximately 99% of negative images but misclassified 39%–51% of images centered on non-reciprocal SV breakpoints (++, +−, −+, and −−) as negatives. It also misclassified reciprocal SV images as either negatives or non-reciprocal SVs (Supplementary Fig. 3). In contrast, EagleC2 correctly classified more than 90% of images centered on non-reciprocal SV breakpoints and achieved near-perfect precision for reciprocal SVs and the negative class.

We next assessed the computational cost of genome-wide scanning using an intact Hi-C dataset containing approximately 2 billion valid contact pairs. Even at 10-bp resolution, EagleC2 completed genome-wide prediction in ∼4 hours, with a peak memory usage of ∼11 GB (Figs. 1i-j).

### The finest resolution for SV detection depends on assay choice and sequencing depth

Chromatin interaction assays differ in their ability to capture contacts at different genomic scales^30, 31^. Having established the computational feasibility of scanning at fine resolutions, we next asked how assay choice and sequencing depth can affect the recognition of known SV signals. We compared HindIII in situ Hi-C, DpnII in situ Hi-C, intact Hi-C, Micro-C, and CTCF ChIA-PET datasets from MCF-7 cells (Supplementary Data 3). To reduce the influence of genomic differences between the MCF-7 cultures used in different experiments, we defined a reference set of 69 SVs supported by both short-read and long-read WGS and showing the expected contact patterns in all included chromatin interaction datasets (Supplementary Data 4).

We observed clear differences among assays in breakpoint-centered contact maps at comparable sequencing depths. These differences were consistent with the fragmentation strategies used by the assays. For example, with approximately 300 million valid contact pairs, a translocation between chromosomes 1 and 3 produced recognizable interaction patterns only at 10-kb or coarser resolutions in HindIII Hi-C maps, whereas the patterns remained recognizable at 500-bp and 1-kb resolutions in DpnII Hi-C and sonication-based CTCF ChIA-PET maps. For Micro-C and intact Hi-C, which use the micrococcal nuclease (MNase) for digestion, the patterns remained recognizable at resolutions as fine as 50-100 bp (Fig. 2a).

**Figure 2.**
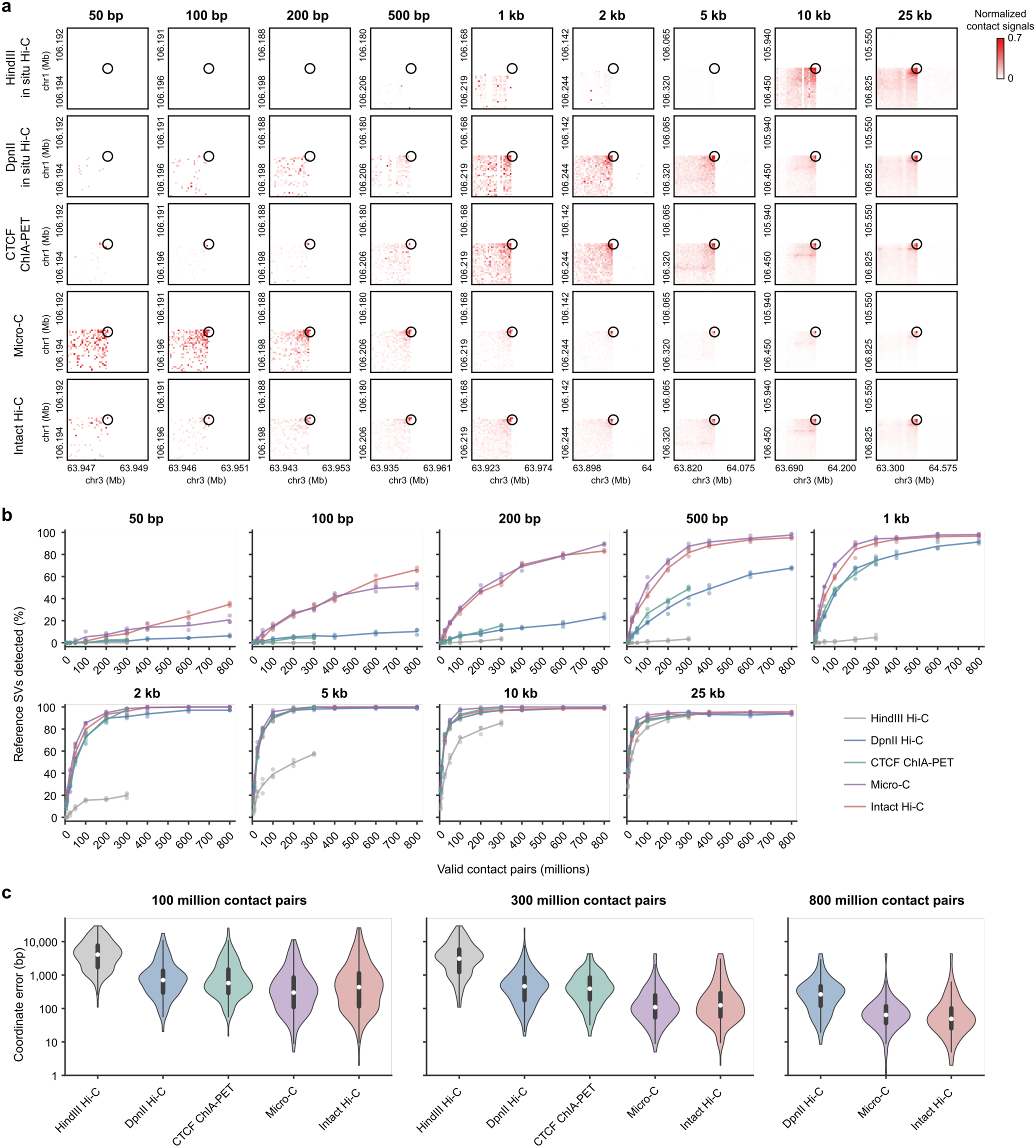
The finest resolution for SV detection depends on assay choice and sequencing depth. **a**, Contact maps of a translocation between chromosomes 1 and 3 in MCF-7 cells, shown at resolutions from 50 bp to 25 kb. Maps were generated from HindIII in situ Hi-C, DpnII in situ Hi-C, CTCF ChIA-PET, Micro-C, and intact Hi-C datasets with approximately 300 million valid contact pairs per assay. Black circles mark the reference breakpoint positions. **b**, Percentage of the 69 reference SVs detected and correctly classified by the EagleC2 ensemble models in breakpoint-centered contact maps across nine resolutions. Sequencing depths range from 5 million to 800 million valid contact pairs, depending on the assay. Each point represents one of three downsampling replicates at a given depth. **c**, Violin plots showing the distributions of breakpoint localization errors (bp) for detected SVs at 100 million, 300 million, and 800 million valid contact pairs. White dots and thick bars indicate medians and interquartile ranges, respectively.

To determine how these differences changed with sequencing depth, we down-sampled the datasets to depths ranging from 5 million to 800 million valid contact pairs, depending on the original depth of each dataset. At each depth and resolution, we applied the EagleC2 ensemble models to submatrices centered on the reference SV breakpoints and calculated the fraction of SVs correctly detected and classified. We observed that increasing sequencing depth generally improved SV detection, with greater depths needed at finer resolutions (Fig. 2b). At 5-kb and 10-kb resolutions, most assays other than HindIII Hi-C detected more than 90% of reference SVs with approximately 100-200 million contact pairs. At 2-kb resolution, comparable performance generally required approximately 200-400 million contact pairs. At 1-kb resolution, Micro-C and intact Hi-C detected more than 90% of reference SVs with approximately 300 million contact pairs, whereas DpnII Hi-C required more than 600 million. For HindIII Hi-C, detection rates decreased markedly at 10-kb and finer resolutions, with only a small fraction of reference SVs detected at 2-kb or finer resolutions.

Differences among assays became more pronounced at subkilobase resolutions. At the highest tested sequencing depths, the MNase-based assays, Micro-C and intact Hi-C, detected more than 90% of reference SVs at 500-bp resolution and approximately 80% or more at 200-bp resolution. In contrast, DpnII Hi-C detected approximately two-thirds of reference SVs at 500 bp and one-quarter at 200 bp. Both MNase-based assays also supported SV detection at 100-bp and 50-bp resolutions, although the fraction of detectable SVs decreased at these finer scales and continued to increase with sequencing depth.

We further compared breakpoint localization errors among detected SVs across assays and sequencing depths (Methods; Fig. 2c and Supplementary Fig. 4). We found that the localization errors generally decreased with increasing sequencing depth, with differences among assays becoming more pronounced at higher depths. At 300 million contact pairs, the median localization error was approximately 3 kb for HindIII Hi-C, 300-500 bp for DpnII Hi-C and CTCF ChIA-PET, and 100-150 bp for Micro-C and intact Hi-C. At 800 million contact pairs, the median error decreased to approximately 50 bp for the MNase-based assays, compared with 265 bp for DpnII Hi-C.

Together, these results show how assay choice and sequencing depth influence the bin sizes at which known SV signals can be recognized.

### EagleC2 improves genome-wide SV detection and breakpoint localization

We next evaluated EagleC2 in de novo genome-wide SV detection by comparing it with EagleC^23^, HiCtrans^18^, Hi-C Breakfinder^12^, HiNT-TL^19^, HiSV^20^, and HiSVision^22^ using three breast cancer cell lines: BT-474, HCC1954, and MCF-7. Each cell line had matched in situ Hi-C, short-read WGS, and nanopore sequencing datasets (Supplementary Data 3), and none of these cell lines were included in the EagleC2 training set.

The Hi-C datasets were generated using MboI, which recognizes the same GATC sequence as DpnII. Guided by the resolution benchmarks described above, we combined genome-wide EagleC2 predictions across resolutions ranging from 1 kb to 1 Mb (Methods). Across the three cell lines, HiCtrans, EagleC2, and EagleC generally reported more SVs than the other methods (Fig. 3a). Using SVs identified by short-read WGS and nanopore sequencing as a reference (Supplementary Data 5), we then evaluated precision and recall for each method under breakpoint matching cutoffs of 100 kb, 10 kb, and 2 kb. A predicted SV was considered matched to a reference SV if both breakpoints fell within the specified distance of the corresponding reference coordinates. At the 100-kb and 10-kb cutoffs, we found that EagleC2 and EagleC substantially outperformed the other methods across all three cell lines, with EagleC2 consistently achieving higher recall than EagleC at comparable precision (Figs. 3b-c). At the more stringent 2-kb cutoff, EagleC2 achieved substantially higher precision and recall than all other methods for both intra-chromosomal and inter-chromosomal SVs (Fig. 3d).

**Figure 3.**
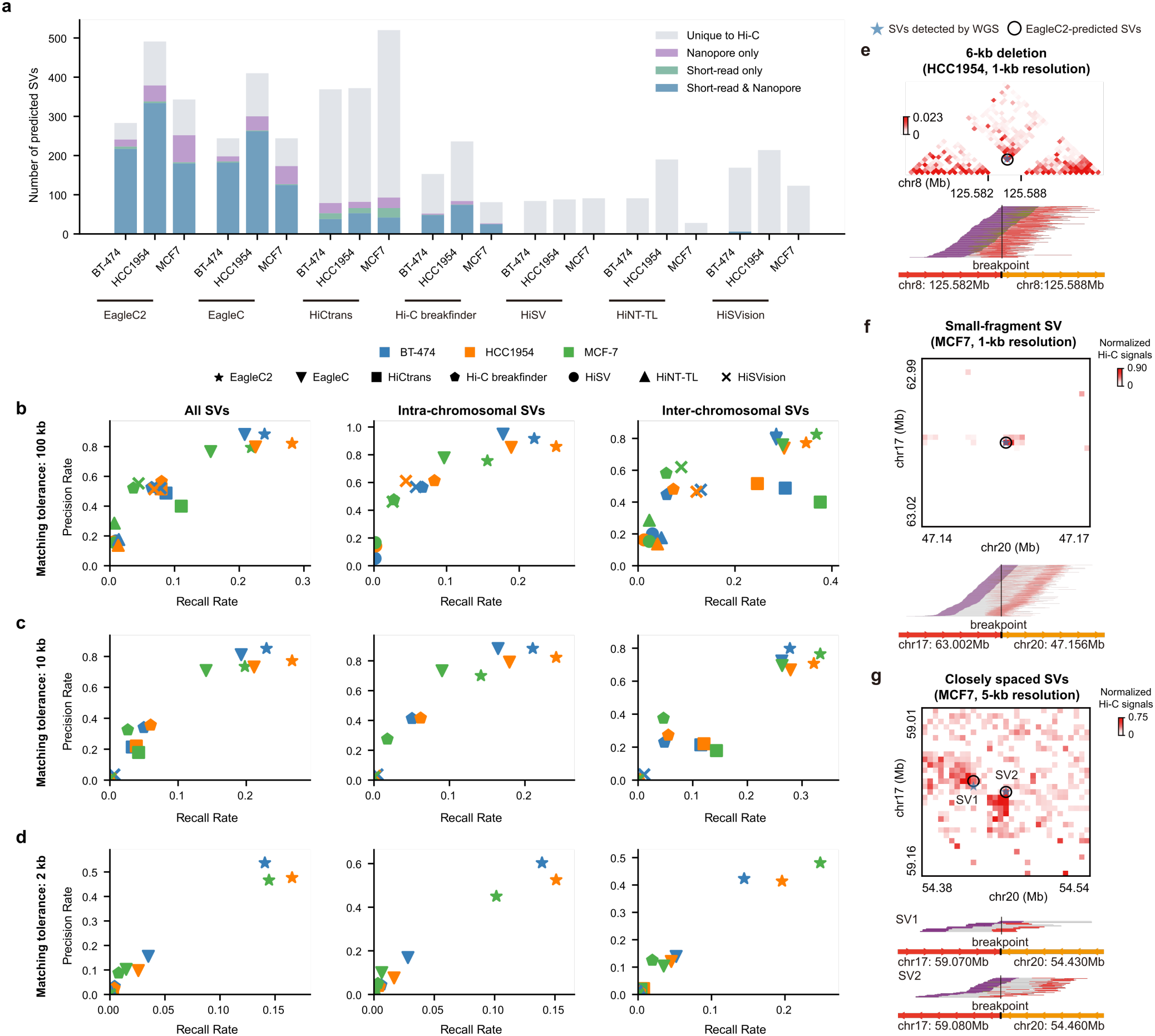
EagleC2 improves genome-wide SV detection and breakpoint localization. **a**, Numbers of SVs predicted by seven Hi-C-based methods in BT-474, HCC1954, and MCF-7 cells. Bar segments indicate whether the predicted SVs were also detected in the corresponding cell line by both short-read WGS and long-read nanopore sequencing, by short-read WGS only, by nanopore sequencing only, or by neither. **b–d**, Precision and recall for all, intra-chromosomal, and inter-chromosomal SVs at breakpoint-matching tolerances of 100 kb (**b**), 10 kb (**c**), and 2 kb (**d**). A match requires both predicted breakpoints of an SV to fall within the specified distance of their corresponding reference breakpoints. Colors indicate cell lines, and maker shapes indicate methods. **e–g**, Examples of SVs detected by EagleC2 and missed by the other Hi-C-based methods. Short-read WGS alignments supporting the corresponding junctions are shown below each Hi-C contact map. Black circles mark the breakpoint pairs predicted by EagleC2, and blue stars mark WGS calls where shown. **e**, A 6-kb deletion in HCC1954, shown at 1-kb resolution. **f**, An SV joining a 2-kb fragment from chromosome 17 to a 4-kb fragment from chromosome 20 in MCF-7, shown at 1-kb resolution. **g**, Two closely spaced SVs in MCF-7, shown at 5-kb resolution.

We then examined SVs detected by EagleC2 but missed by all other methods. Direct scanning at 1-kb and 2-kb resolutions enabled EagleC2 to identify small SVs near the diagonal and rearrangements involving small fragments whose signals were not recognizable at coarser resolutions. For example, EagleC2 identified a 6-kb deletion in HCC1954 (Fig. 3e) and an SV joining a 2-kb fragment from chromosome 17 to a 4-kb fragment from chromosome 20 in MCF-7 (Fig. 3f). In addition, EagleC2 identified SVs in regions containing multiple nearby breakpoints, where the signals associated with individual rearrangements formed clustered or complex contact patterns within a local window (Fig. 3g). Together, these results show that EagleC2 improves genome-wide SV detection and breakpoint localization and recovers rearrangements involving small fragments or complex contact patterns.

### EagleC2 complements WGS-based SV calling in repetitive regions

We next asked whether EagleC2 could identify additional SVs missed by WGS callers. For this analysis, we selected HCC1954 because multiple independent short-read and long-read WGS datasets were available for validating SV predictions. We applied EagleC2 to a deeply sequenced Arima-based Hi-C dataset from this cell line (Supplementary Data 3)^32^. Given the greater sequencing depth of this dataset and the use of multiple restriction enzymes for chromatin fragmentation in Arima Hi-C^33^, we reasoned that this dataset could support SV detection at finer resolutions than the MboI-based in situ Hi-C datasets analyzed above. We therefore extended genome-wide scanning to 500-bp resolution and combined predictions across resolutions ranging from 500 bp to 1 Mb (Methods).

In total, EagleC2 identified 1,029 SVs in this dataset. We grouped these SVs according to their finest detection resolution, with 63.3% falling into the 500-bp and 1-kb groups (Fig. 4a). The proportion of intra-chromosomal SVs was generally higher in the finer-resolution groups. Among intra-chromosomal SVs, those detected at finer resolutions tended to have shorter breakpoint spans than those detected only at coarser resolutions (Fig. 4b).

**Figure 4.**
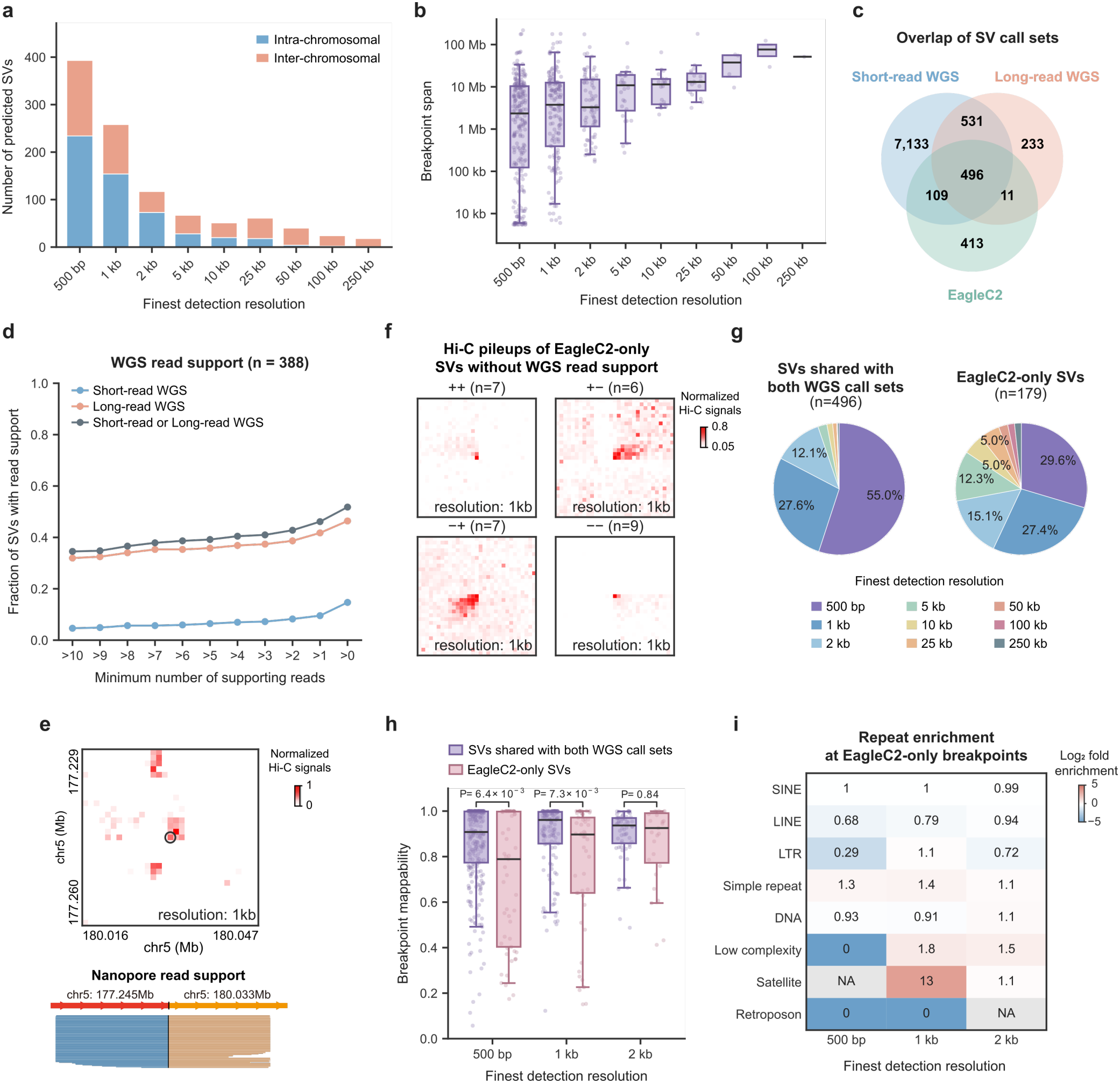
EagleC2 complements WGS-based SV calling in repetitive regions. For each box plot in this figure, the center line indicates the median, the box limits represent the upper and lower quartiles, and the whiskers extend to 1.5 times the interquartile range. **a,** Numbers of intra-chromosomal and inter-chromosomal SVs detected by EagleC2 in the HCC1954 Arima Hi-C dataset, grouped by the finest resolution at which each SV was detected. **b**, Box plots showing the distributions of genomic distances between the two breakpoints of intra-chromosomal SVs, grouped by finest detection resolution. Each dot represents one SV. **c**, Venn diagram showing the overlap among the EagleC2, short-read WGS, and long-read WGS SV call sets. **d**, Fraction of the 388 EagleC2 SVs missed by all individual WGS callers that have short-read support, long-read support, or support from either sequencing type, across thresholds for the number of supporting reads. **e**, An EagleC2-only SV on chromosome 5 supported by reads from an independent nanopore sequencing dataset. The Hi-C contact map is shown at 1-kb resolution, with the predicted breakpoint pair marked by a black circle and supporting read alignments shown below. **f**, Aggregate Hi-C contact maps centered on EagleC2-only SVs without WGS read support, grouped by fusion orientation. The maps are displayed at 1-kb resolution and include SVs whose finest detection resolution was 500 bp or 1 kb. The number of SVs contributing to each map is indicated. Aggregate maps for SVs detected at coarser resolutions are shown in Supplementary Fig. 6. **g**, Distributions of finest detection resolutions for SVs shared with both short-read and long-read WGS call sets (n = 496) and EagleC2-only SVs supported by at least two WGS reads (n = 179). **h**, Breakpoint mappability in the same two groups at finest detection resolutions of 500 bp, 1 kb, and 2 kb. For each SV, we calculated the mean mappability across the two bins corresponding to its breakpoints. P values were calculated using the Mann–Whitney U test. **i**, Enrichment of DNA repeat annotations at breakpoints of read-supported EagleC2-only SVs relative to breakpoints of SVs shared with both WGS call sets. Numbers show fold enrichment, and colors show log₂ fold enrichment.

We then compared the EagleC2 predictions with SV call sets from WGS. For each WGS dataset, we retained only SVs reported by at least two callers (Methods). We then merged the resulting SV sets across datasets separately for short-read and long-read WGS. Overall, 59.9% of EagleC2 predictions (616 / 1,029) were present in at least one of these two WGS call sets, whereas 413 SVs were detected only by EagleC2 in this comparison (Fig. 4c). Even when we considered all WGS calls, including those reported by only one caller, 388 of these 413 SVs remained unreported by any WGS caller in any dataset.

By directly examining the original WGS read alignments, we found that 51.8% of these 388 SVs were supported by at least one WGS read and 46.1% by at least two reads. Long-read sequencing supported a larger fraction of these SVs than short-read sequencing (Fig. 4d). Figure 4e shows an example of an EagleC2-only SV with read support from an independent nanopore sequencing dataset, with additional examples provided in Supplementary Fig. 5. For SVs without WGS read support, we aggregated breakpoint-centered Hi-C maps at different resolutions and observed the expected interaction blocks for different fusion types (Fig. 4f and Supplementary Fig. 6). It has been shown that independently maintained cultures of the same cancer cell line can acquire substantial genetic differences^34^, which may partly explain why some of these SVs lacked WGS read support.

To reduce the potential influence of such clonal differences, we focused on the 179 EagleC2-only SVs supported by at least two WGS reads. We compared these SVs with the 496 EagleC2 predictions shared with both WGS call sets (Fig. 4c). Most of the shared SVs were detected at 2 kb or finer, whereas a larger fraction of the EagleC2-only SVs were detected only at coarser resolutions (Fig. 4g). We next asked whether genomic features around the breakpoints might explain why these SVs were missed by WGS callers. Compared with the shared SVs, the EagleC2-only SVs generally had lower breakpoint mappability (Fig. 4h), and their breakpoints were enriched for simple repeats and satellite sequences (Fig. 4i). We observed similar trends when we used the SVs shared between EagleC2 and each WGS call set separately as the comparison group (Supplementary Fig. 7).

Together, these results demonstrate that EagleC2 complements WGS-based SV calling by identifying additional rearrangements, particularly in regions with low mappability and repetitive sequences.

### EagleC2 detects subkilobase germline SVs in karyotypically normal cells

Hi-C datasets from GM12878 have often been used as negative controls for SV detection^12^. However, long-read sequencing and pedigree-based validation have identified numerous small germline SVs in NA12878^24^. Given the ability of EagleC2 to scan Hi-C maps at fine resolutions, we asked whether these SVs could also be detected from Hi-C data. We applied EagleC2 to a deeply sequenced intact Hi-C dataset from GM12878 containing over 15 billion valid contact pairs (Supplementary Data 3). Because this dataset contained substantially more contacts than those used in the assay benchmarks above, we extended genome-wide scanning to 10-bp resolution and combined predictions across resolutions ranging from 10 bp to 1 Mb (Methods).

In total, EagleC2 identified 3,180 SVs in this dataset (Supplementary Data 6). The finest detection resolution was 100 bp or finer for 88.9% of these SVs and 5 kb or coarser for only 3.5% (Fig. 5a). Of the 3,180 SVs, 2,941 (92.5%) were intra-chromosomal, and nearly half of these (1,424; 48.4%) spanned 100 bp–1 kb (Fig. 5b). For example, EagleC2 detected a 120-bp deletion on chromosome 9 (chr9: 27,788,190–27,788,310) and a 700-bp duplication on chromosome 10 (chr10: 39,381,750–39,382,450) (Fig. 5c).

**Figure 5.**
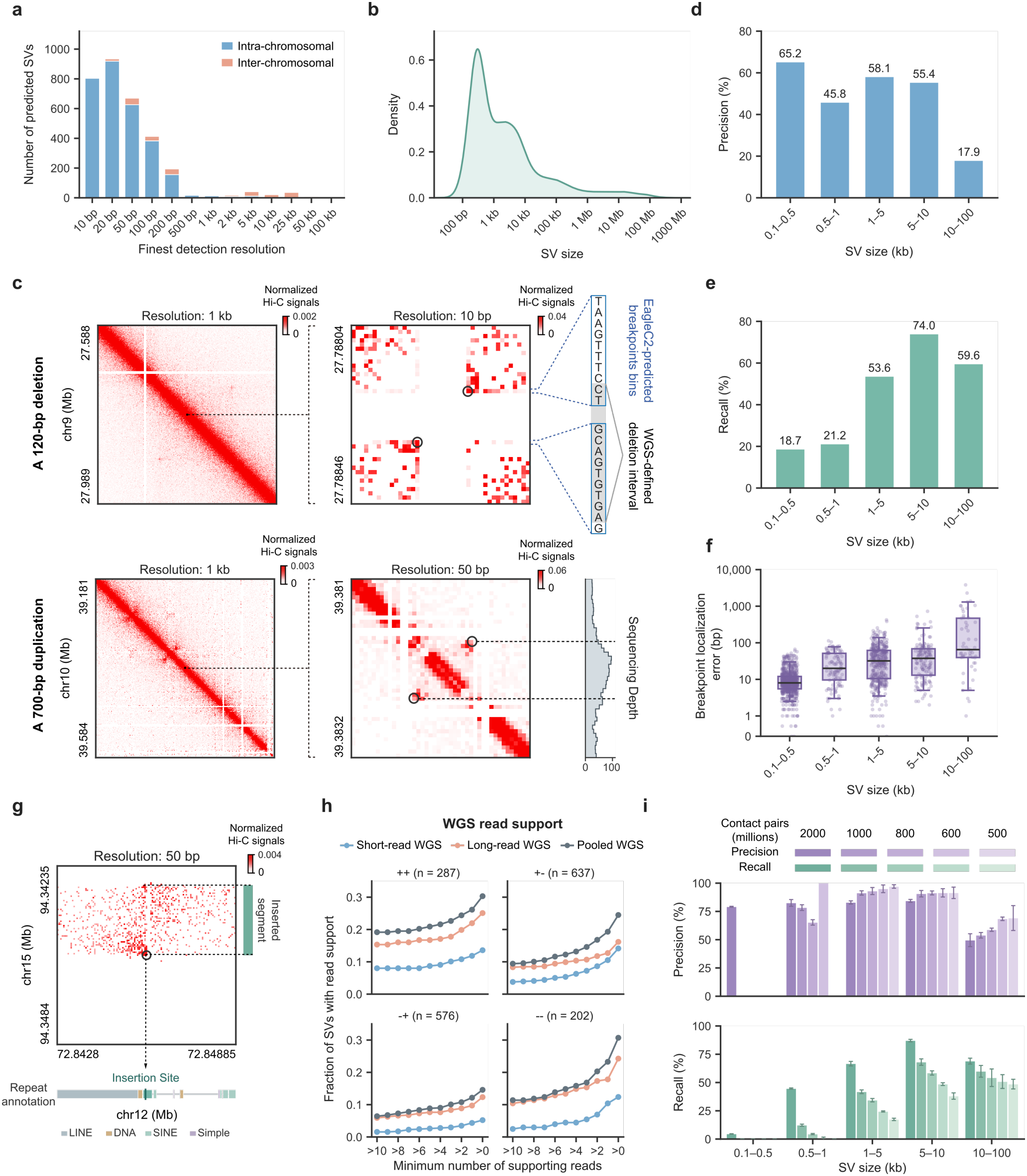
EagleC2 detects subkilobase germline SVs from GM12878 intact Hi-C data. **a**, Numbers of intra-chromosomal and inter-chromosomal SVs detected by EagleC2, grouped by the finest resolution at which each SV was detected. **b**, Size distribution of predicted intra-chromosomal SVs. **c**, Hi-C contact maps showing a 120-bp deletion on chromosome 9 (top) and a 700-bp duplication on chromosome 10 (bottom). Black circles mark EagleC2 predictions. The sequence inset compares the predicted breakpoint bins with the WGS-defined deletion interval. The profile beside the duplication map shows read coverage across the locus. **d-e**, Precision (**d**) and recall (**e**) of EagleC2, evaluated against the Platinum Pedigree benchmark. **f**, Breakpoint localization errors for predictions that matched the reference set, grouped by predicted SV size. For the box plot, the center line indicates the median, the box limits represent the upper and lower quartiles, and the whiskers extend to 1.5 times the interquartile range. **g**, Hi-C contact map showing an SV predicted by EagleC2 that links a 2,276-bp fragment from chromosome 15 to its insertion site on chromosome 12. The black circle marks the predicted breakpoint pair, and the green bar indicates the inserted segment. Repeat annotations around the insertion site are shown below the map. **h**, Fraction of EagleC2 predictions without a benchmark match that have short-read, long-read, or pooled WGS read support at different thresholds for the number of supporting reads, grouped by fusion orientation. **i**, Precision (top) and recall (bottom) of EagleC2 after downsampling the intact Hi-C data to depths ranging from 500 million to 2 billion valid contact pairs. The 1,471 Platinum Pedigree SVs detected in the full-depth dataset served as the reference set. Each bar shows the mean of three downsampling replicates, and error bars indicate ±1 standard deviation.

To evaluate the accuracy of these predictions, we compared them with the Platinum Pedigree benchmark^24^. Because EagleC2 does not directly call insertions, we restricted the reference set to deletions and inversions longer than 100 bp, yielding a total of 5,682 reference SVs (5,638 deletions and 44 inversions). Overall, 46.4% of EagleC2 predictions (1,475 / 3,180) matched reference SVs, with higher precision for intra-chromosomal SVs spanning 100 bp–10 kb (60.1%; 1,421 / 2,364) (Fig. 5d). EagleC2 recovered 25.9% of the reference SVs (1,471 / 5,682), with recall reaching 58.1% (586 / 1,009) for SVs spanning 1–100 kb (Fig. 5e). Most reference SVs smaller than 1 kb that were missed by EagleC2 lacked recognizable contact patterns at 100-bp or finer resolutions, which may partly explain the lower recall in this size range (Supplementary Fig. 8). For predictions that matched reference SVs, breakpoint localization errors generally increased with SV size, from a median of 8 bp for SVs spanning 100–500 bp to 65 bp for those spanning 10–100 kb (Fig. 5f).

Interestingly, although we excluded insertions from the above comparison, we found that some inter-chromosomal predictions corresponded to known germline insertions. For example, EagleC2 identified an SV linking a 2,257-bp fragment from chromosome 15 (chr15: 94,343,061–94,345,318) to its insertion site on chromosome 12 (Fig. 5g), with additional examples provided in Supplementary Fig. 9. These observations suggest that EagleC2 can detect insertion-associated junctions when the inserted sequence can be mapped to a source region in the reference genome.

For EagleC2 predictions that did not match the reference SVs in the initial benchmark, we sought additional support by examining read alignments from multiple WGS datasets (Supplementary Data 3). Depending on the fusion orientation, 14.6%–30.7% of these predictions were supported by at least one WGS read (Fig. 5h). Overall, 58.6% of EagleC2 predictions (1,865 / 3,180) either matched reference SVs or were supported by at least one WGS read. Similar to what we observed in cancer cells, these additional predictions generally spanned larger genomic distances and were detected at coarser resolutions than those matched to the reference set. Their breakpoints were also enriched for satellite sequences (Supplementary Fig. 10), further supporting the complementary role of Hi-C in detecting SVs in repetitive regions.

We next asked how sequencing depth affects the detection of germline SVs. We down-sampled the intact Hi-C dataset to depths ranging from 500 million to 2 billion valid contact pairs and used the 1,471 reference SVs detected in the full-depth dataset as the reference set for this analysis. EagleC2 generally achieved higher precision but lower recall at lower sequencing depths (Fig. 5i). With 500 million contact pairs, precision exceeded 90% for SVs spanning 1–10 kb and 65% for SVs larger than 10 kb. At this depth, EagleC2 recovered 48.6% of the reference SVs larger than 10 kb but detected no subkilobase SVs. Increasing the sequencing depth to 2 billion contact pairs improved recall for SVs spanning 500 bp–1 kb to 44.7%. Together, these results demonstrate that EagleC2 extends Hi-C-based SV detection to subkilobase germline variants in karyotypically normal cells.

### Application of EagleC2 to single-cell Hi-C data reveals extensive SV heterogeneity

In our original EagleC study, we showed as a proof of concept that known SVs could also be detected at the single-cell level^23^. However, its limited performance on single-cell data has restricted its use in further biological analyses. Having established the power of EagleC2 in detecting a broad range of SVs, we next evaluated its ability to resolve SV heterogeneity within tumors using single-cell Hi-C data. To this end, we analyzed a previously published droplet-based single-cell Hi-C dataset profiling glioblastoma cells before and after treatment with erlotinib, a tyrosine kinase inhibitor targeting EGFR^35^.

In the original single-cell Hi-C study, cells were grouped into five clusters based on genome-wide chromatin contacts, which we refer to here as HC0–HC4. Using the provided cluster labels, we reproduced the major treatment-associated shifts in cell composition and ecDNA profiles, including the loss of ecEGFR signals and emergence of ecMDM2 signals after treatment (Supplementary Fig. 11).

Here, we applied EagleC2 to a pseudo-bulk contact map generated by aggregating all single cells and identified 1,233 candidate SVs. Using SV-centered contact features, we re-clustered individual cells into six groups (C0–C5) (Methods; Fig. 6a). Consistent with the original clustering, we observed pronounced treatment-associated shifts in cell composition. Clusters C2 and C3 were enriched before treatment but largely disappeared afterward, whereas clusters C1, C4, and C5 were enriched after treatment. In contrast, C0 was detected in both conditions, accounting for 13.4% of cells before treatment (GBM39) and 7.5% of cells after treatment (GBM39-ER) (Figs. 6b, 6d).

**Figure 6.**
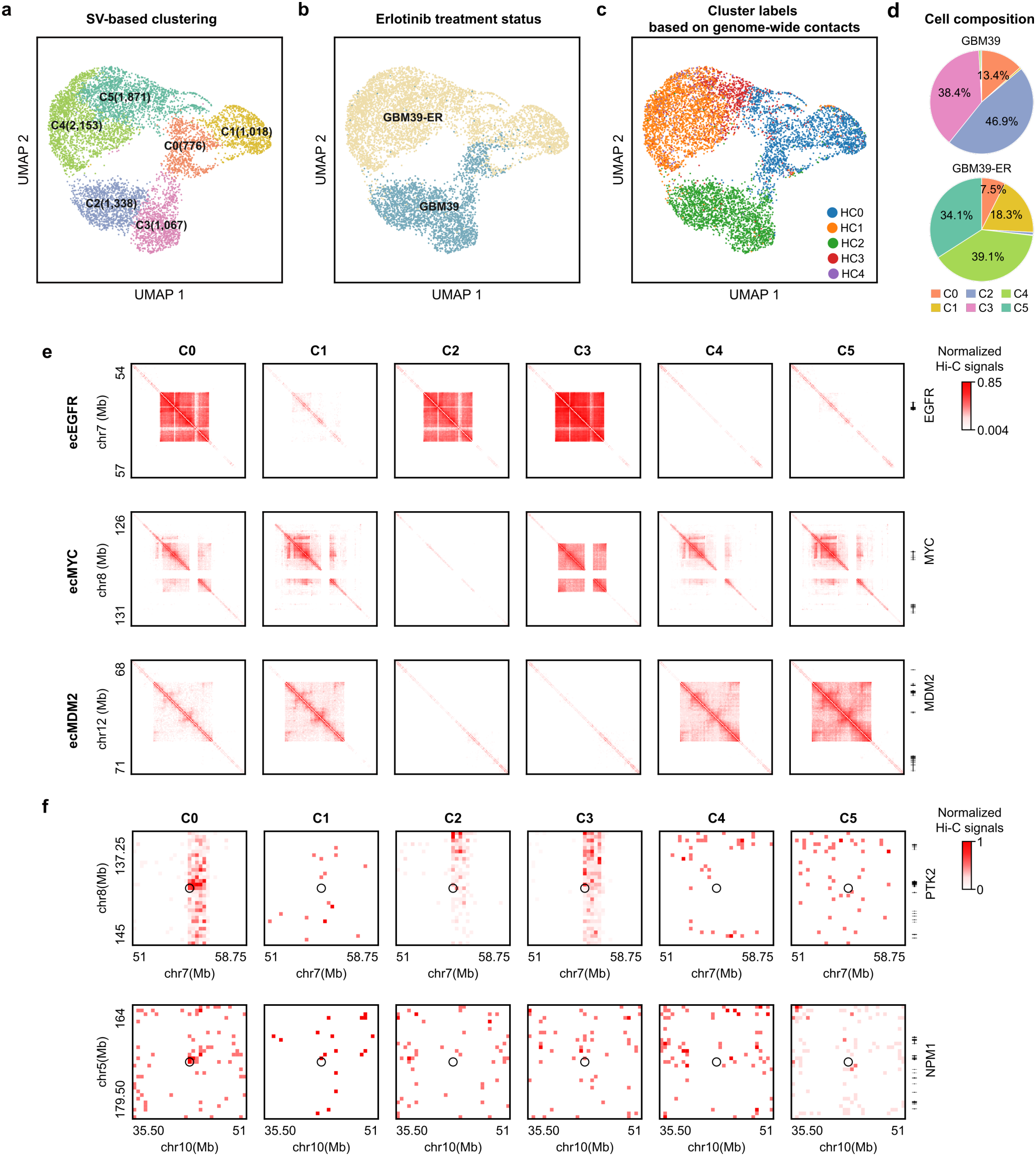
Application of EagleC2 to single-cell Hi-C data reveals extensive SV heterogeneity. EagleC2 was applied to previously published droplet-based single-cell Hi-C data from glioblastoma cells before (GBM39) and after (GBM39-ER) erlotinib treatment. **a,** UMAP projection of glioblastoma cells based on SV-associated chromatin contact features, colored by EagleC2-defined clusters (C0–C5). Each point represents one cell, and the number of cells for each cluster is indicated in parentheses. **b**, The same UMAP projection colored by erlotinib treatment status. **c**, The same UMAP projection colored by the original cluster labels (HC0–HC4), which were derived from genome-wide chromatin contacts in the published study. **d**, Proportions of cells assigned to each EagleC2-defined cluster in GBM39 and GBM39-ER. **e**, Hi-C contact maps at loci corresponding to three extrachromosomal DNA (ecDNA) species (ecEGFR, ecMYC, and ecMDM2) across clusters C0–C5. Maps are shown at 25-kb resolution. **f**, Hi-C contact maps centered on two C0-specific SVs involving *PTK2* (top row, 250-kb resolution) and *NPM1* (bottom row, 500-kb resolution). Maps are shown across clusters C0–C5. Black circles mark the breakpoint pairs.

The SV-defined clusters also revealed additional heterogeneity within populations that had been grouped together based on genome-wide chromatin contacts. For example, C2 and C3 both corresponded primarily to HC2, whereas C0 and C1 both corresponded to HC0 (Fig. 6c). However, these populations showed distinct ecDNA profiles (Fig. 6e). C2 was enriched for ecEGFR, whereas C3 harbored both ecEGFR and ecMYC. Similarly, C0 was enriched for all three ecDNAs, whereas C1 was enriched for ecMYC and ecMDM2 but relatively depleted of ecEGFR. C4 and C5 were also enriched for ecMYC and ecMDM2 but showed little ecEGFR signal. Given that C0 was detected both before and after treatment, we speculate that it may represent a pre-existing population contributing to erlotinib resistance.

To examine the structural variations associated with these subpopulations, we compared SV-associated contact patterns across the six clusters (Supplementary Fig. 12). Notably, we identified cluster-specific SVs involving genes implicated in glioma biology. In particular, C0 harbored SVs involving *PTK2* and *NPM1* (Fig. 6f). *PTK2* encodes focal adhesion kinase (FAK), a mediator of glioma cell invasion^36^, and *NPM1* supports the proliferation of glioblastoma-derived stem cells^37^. Together, these results demonstrate that EagleC2 can identify SV-defined subpopulations with distinct ecDNA profiles and reveal treatment-associated changes in tumor cell composition, providing a framework for investigating how structural variations contribute to tumor heterogeneity and treatment response.

## Discussion

Historically, Hi-C has been regarded primarily as a tool for detecting large-scale SVs, typically those spanning over 1 Mb^12, 14, 18, 19, 38^. In our previous work, we developed EagleC and showed that Hi-C could also detect sub-megabase SVs^23^. Here, we observed that SV-associated contact patterns are strongly resolution dependent, and many SVs can only be recognized at much finer resolutions, where direct genome-wide scanning becomes computationally impractical with existing methods. To address this limitation, we developed EagleC2 by combining a lightweight FCN with ensemble classification, enabling efficient genome-wide scanning at bin sizes as small as 10 bp and extending Hi-C-based SV detection to subkilobase scales. Using intact Hi-C data from karyotypically normal cells, we demonstrated its ability to detect germline SVs involving fragments as short as approximately 100 bp. The improved ensemble models also enable EagleC2 to detect complex SVs with non-canonical contact patterns. Furthermore, we identified additional SVs missed by WGS callers and found that their breakpoints were enriched for simple repeats and satellite sequences. These advances strengthen the role of chromatin interaction assays as a complement to WGS, with the unique ability to reveal both a broad range of structural variations and their associated changes in 3D genome organization in a single experiment.

In our original EagleC study, we showed that chromatin interaction assays beyond Hi-C could also be used for SV detection. However, it remained unclear how assay choice and sequencing depth might affect the visibility of SV signals across resolutions. Our benchmarks show that increasing sequencing depth generally improves recognition of known SV signals, with greater depths needed at finer resolutions. Differences among assays were consistent with their fragmentation strategies, which influence both the density and genomic distribution of potential ligation sites. DpnII and HindIII recognize 4-bp and 6-bp motifs, respectively. Assuming independent, equally frequent bases, their recognition sites have expected mean spacings of 256 bp and 4,096 bp, although the actual spacing varies across the genome. MNase-based assays are not constrained by a fixed recognition motif and can therefore support finer sampling around SV breakpoints. Sonication-based ChIA-PET also does not require fixed recognition motifs, but the sizes of the sonicated fragments influence how precisely contacts can be localized. In our benchmarks, MNase-based Micro-C and intact Hi-C supported SV signal recognition at finer resolutions than DpnII Hi-C and sonication-based ChIA-PET, whereas HindIII Hi-C generally required coarser contact maps. Together, these results provide practical guidance for choosing assays and sequencing depths when using chromatin interaction data to detect SVs.

Single-cell Hi-C, spatial Hi-C, and related multimodal assays provide opportunities to investigate SV heterogeneity together with changes in gene regulation and 3D genome organization within tumors^35, 39–44^. By applying EagleC2 to a droplet-based single-cell Hi-C dataset from glioblastoma^35^, we demonstrated that SV-associated contact features could capture treatment-associated shifts in cell composition and distinguish populations with different ecDNA profiles. Notably, these features revealed additional heterogeneity within populations that had been grouped together based on genome-wide chromatin contacts. We also identified a subpopulation detected both before and after treatment that harbored SVs involving *PTK2* and *NPM1*, genes implicated in glioma cell invasion and glioblastoma-derived stem cell proliferation, respectively^36, 37^. These findings highlight the potential of EagleC2 to identify SV-defined subpopulations and guide studies of how specific rearrangements may contribute to tumor heterogeneity and treatment response.

We note that subkilobase SV detection remains incomplete, with only a small fraction of reference germline SVs smaller than 1 kb recovered. Previous studies have shown that local chromatin properties and digestion conditions can influence the abundance and genomic distribution of DNA fragments recovered after MNase digestion^45, 46^. Such variation in fragmentation may leave too few contacts around some breakpoints to generate recognizable patterns, even in deeply sequenced datasets (Supplementary Fig. 8). Experimental protocols that yield more uniform contact coverage across the genome may therefore increase sensitivity to subkilobase SVs. Further improvements in model architecture and additional training on difficult examples may also help recover more SVs. To support these efforts, we have released all training samples and provide a modular framework that allows the community to develop and integrate new models into EagleC2.

## Methods

### Chromatin interaction data processing and benchmarking of Hi-C-based SV callers

We processed chromatin interaction datasets using runHiC (https://pypi.org/project/runHiC/; v0.10.0), which implements the 4DN Hi-C data processing pipeline^47^ and includes optimized code for generating contact maps and applying the iterative correction and eigenvector decomposition (ICE) algorithm^48^.

To evaluate EagleC2 at lower sequencing depths, we down-sampled chromatin interaction data from MCF-7 and GM12878 to a range of target contact counts using the “sample” command in pairtools^49^. We used runHiC to generate contact matrices from the resulting “.pairs.gz” files at 50-bp resolution for MCF-7 and 10-bp resolution for GM12878. With the same package, we then generated matrices at coarser resolutions and applied ICE normalization at all resolutions.

For most analyses, we used ICE-normalized contact maps for SV prediction because ICE can be readily applied to contact maps at subkilobase resolutions. For the benchmark in Fig. 3, we ran EagleC2 on copy number variation (CNV)-normalized maps generated with NeoLoopFinder (https://github.com/XiaoTaoWang/NeoLoopFinder; v0.4.3.post2)^2^ to enable direct comparison with the original EagleC, which used CNV-normalized maps^23^.

We benchmarked EagleC2 against existing Hi-C-based SV callers using Hi-C datasets from BT-474, HCC1954, and MCF-7. For EagleC, we used the predictions from our original study^23^. We ran Hi-C breakfinder (https://github.com/dixonlab/hic_breakfinder), HiNT-TL (https://github.com/parklab/HiNT; v2.2.8), HiCtrans (https://github.com/ay-lab/HiCtrans; hictrans.v3.R), HiSV (https://github.com/GaoLabXDU/HiSV), and HiSVision (https://github.com/dcy99/HiSVision) according to their documented workflows, using default or recommended parameters unless otherwise specified.

### Detection of SVs from whole-genome sequencing data

We aligned paired-end short reads to the hg38 reference genome using BWA-MEM (v0.7.17) and removed duplicate reads using Picard (https://github.com/broadinstitute/picard; v2.6.0). We called SVs from the resulting BAM files using Delly (https://github.com/dellytools/delly; v0.8.7), Smoove (https://github.com/brentp/smoove; v0.2.6), Manta (https://github.com/Illumina/manta; v1.6.0), and TIDDIT (https://github.com/SciLifeLab/TIDDIT; v3.9.7). We used parameters “-t ALL -q 20 -s 15” for Delly and default parameters for Smoove, Manta, and TIDDIT. To visualize read-level support for individual SVs, we used Svviz (https://github.com/svviz/svviz; v1.6.2)^50^ to plot read alignments around the breakpoints.

We aligned nanopore reads to the hg38 reference genome using minimap2 (https://github.com/lh3/minimap2; v2.20) with parameters “-ax map-ont -L”. We called SVs from the resulting BAM files using Sniffles (https://github.com/fritzsedlazeck/sniffles; v2.2), SVIM (https://github.com/eldariont/svim; v1.4.2), cuteSV (https://github.com/tjiangHIT/cuteSV; v2.1.1), and Severus (https://github.com/KolmogorovLab/Severus; v1.5), all with default parameters. To visualize long-read alignments around SV breakpoints, we used code adapted from Svviz. The modified code is available at https://github.com/XiaoTaoWang/EagleC2/blob/main/manuscript_analysis/svviz-nanopore.py.

### Construction of reference SV sets

We constructed reference SV sets separately for the analyses in Figs. 3–5.

For the benchmark in Fig. 3, we excluded intra-chromosomal SVs of 5 kb or less from the short-read and nanopore WGS call sets. We used the union of the filtered call sets as the reference for evaluating precision and their intersection as the reference for evaluating recall.

For Fig. 4, we constructed reference SV sets from three short-read WGS datasets and two nanopore WGS datasets. For each dataset, we generated a consensus SV call set from PASS calls reported by Delly, Manta, Smoove, and TIDDIT for short-read WGS, or by Sniffles, SVIM, cuteSV, and Severus for nanopore WGS. We treated two calls as the same SV if they involved the same chromosome pair and each breakpoint was within 500 bp of its counterpart. We retained an SV only if at least two callers reported matching calls. For each retained SV, we randomly selected one of the supporting callers and used its reported breakpoint coordinates in the consensus set. We then merged the consensus sets across datasets using the same breakpoint-matching criteria to obtain one non-redundant reference SV set for short-read WGS and one for nanopore WGS. We excluded intra-chromosomal SVs of 5 kb or less from both reference sets.

For Fig. 5, we retained only deletions and inversions longer than 100 bp from the Platinum Pedigree SV calls for NA12878 on GRCh38. After collapsing records with identical breakpoint coordinates, SV type, and length, the reference set comprised 5,682 SVs (5,638 deletions and 44 inversions). We used this set to evaluate the precision, recall, and breakpoint error of EagleC2 predictions.

### Collection of training, validation, and test samples for EagleC2

We collected 50 Hi-C datasets with matched WGS data from cancer cell lines and patient samples spanning a range of tumor types (Supplementary Data 1). We manually excluded SVs detected by WGS that lacked Hi-C support or whose contact patterns were inconsistent with their fusion orientations. This yielded a high-confidence set of 2,224 SVs (Supplementary Data 2), which we randomly divided into training, validation, and test sets at a ratio of 93:5:2.

For each SV, we extracted 31×31 submatrices centered on its breakpoint pair from the corresponding Hi-C maps at 5-kb, 10-kb, 25-kb, 50-kb, 100-kb, 250-kb, 500-kb, and 1-Mb resolutions. We generated images using raw, CNV-normalized, or ICE-normalized contact signals. For intra-chromosomal images, we divided each matrix entry by the average contact frequency at the same genomic separation. We then applied min–max scaling to each image. We retained only images with a visible Hi-C contact pattern consistent with the fusion orientation of the corresponding SV. We augmented the images independently within each of the training, validation, and test sets using the following four procedures:

1. We randomly flipped or rotated individual images to generate alternative fusion orientations.
2. To simulate contact patterns at different sequencing depths, we down-sampled the contact counts in each 31×31 submatrix. For a submatrix extracted at a given resolution, we drew a target contact count *N* from a log-uniform distribution between 5 × 10^4^ and 2 × 10^9^. We set the sampling probability to *p* = *min*(*N*⁄*N_total_* , 0.999999), where *N_total_* was the total number of contacts in the original genome-wide map. For each entry with an observed contact count *M_i_*_j_, we drew a new count from *Binomial*(*M_i_*_j_, *p*). When applying ICE or CNV normalization, we used the corresponding bias vectors from the original contact map. We compared the down-sampled and original submatrices under the same normalization and discarded the down-sampled image if the Spearman correlation coefficient was below 0.6. We then applied min–max scaling to the retained images.
3. Using the resulting pool of min–max scaled images, we generated additional images containing complex SV contact patterns by combining two or three images. To ensure comparable background structures and signal intensities, all images used for each combination were derived from the same biological sample at the same resolution using the same normalization method. We randomly chose one image as the reference and selected one or two donor images so that all selected images had distinct fusion orientations. We set the center pixel of each 31×31 image to (0, 0), with coordinates ranging from -15 to 15 along both axes. The “+−”, “++”, “−+”, and “−−” orientations corresponded to the first, second, third, and fourth quadrants, respectively.

For each donor, we extracted a rectangular block extending from the center of the donor image into the quadrant corresponding to its fusion orientation. We then placed the block in the same quadrant of the reference image. To position the block, we randomly chose an offset between 6 and 10 pixels along each axis. These offsets gave the coordinates of the block corner closest to (0, 0), with the sign of each coordinate determined by the quadrant. For example, a block extending from (0, 0) into the first quadrant of a “+-” donor image could replace a region of the same size beginning at (8, 7) in the first quadrant of the reference image. When we had two donors, we repeated this procedure for the second donor in its own quadrant. The resulting image retained the original breakpoint-centered pattern of the reference image and contained one or two additional SV-like patterns away from the center.

1. We used the same pool of images to generate reciprocal SV patterns. For the “++/−−” class, for example, we randomly selected one “++” image and one “−−” image from the same biological sample, with the same resolution and normalization method and similar sequencing depths. We randomly chose one image as the reference and extracted a rectangular block extending from the center of the other image into the quadrant corresponding to its fusion orientation. We inserted this block into the complementary quadrant of the reference image, with an offset of 0 or 1 pixel from the center along each axis. The quadrant determined the sign of each offset. This placed the two complementary contact patterns at or immediately adjacent to the same central breakpoint. We used the same procedure to combine “+−” and “−+” images for the “+−/−+” class.

Throughout these augmentation procedures, we produced approximately equal numbers of images for the six SV fusion classes (“++”, “+−”, “−+”, “−−”, “++/−−”, and “+−/−+”).

We then generated negative images from five sources:

1. We shifted positive samples so that the SV-like contact patterns were preserved but the breakpoints were displaced from the center.
2. We extracted images centered on chromatin loops or A/B compartment boundaries from normal cell lines and tissues (Supplementary Data 7).
3. We extracted images centered on randomly selected non-zero pixels from normal Hi-C maps.
4. We applied preliminary FCN models trained on the positive images and the first three types of negatives to normal Hi-C datasets. Because we expected few SVs in these datasets, we treated pixels with predicted probabilities between 0.25 and 0.6 as candidate hard negatives. We repeated this procedure over multiple rounds. In each round, we added the newly identified hard negatives to the negative pool, retrained the FCN, and applied the updated model to additional normal Hi-C datasets.
5. We applied the FCN from the final round to the 50 cancer Hi-C datasets and manually reviewed high-scoring predictions to identify SV-like patterns that were unlikely to represent true SVs (Supplementary Fig. 13). These predictions often fell at the corner of an SV interaction block or at the edge of a CNV-associated contact block. However, they generally lacked the expected decay in contact frequency with increasing distance from the predicted pixel within the quadrant corresponding to the predicted fusion orientation. We also found no support for these predictions in the matched WGS data. We used the FCN-predicted orientations to augment these hard negatives using the procedures described above. We then added the resulting images to the negative pool and retrained the FCN.

We applied distance normalization to intra-chromosomal negative images and min–max scaled each negative image. After augmentation, we divided the negative images into training, validation, and test sets. The final training set contained 4,660,538 positive and 10,405,021 negative images. The validation set contained 240,268 positive and 763,940 negative images, and the test set contained 26,129 positive and 254,214 negative images.

### Implementation of the FCN model in EagleC2

The first stage of EagleC2 uses a fully convolutional network (FCN) to identify candidate SVs across Hi-C contact maps (Supplementary Fig. 14). Unlike EagleC, which uses a conventional CNN to classify each image patch independently, the FCN architecture replaces the terminal fully connected layers with convolutional layers, enabling dense prediction directly on Hi-C matrices of varying sizes during inference. To reduce the computational cost of genome-wide inference, particularly at ultrahigh resolutions, we used a lightweight FCN architecture. For training, we cropped each 31×31 image described above to its central 21×21 region.

The FCN consisted of three convolutional layers with 32, 64, and 128 filters, respectively. Each layer used 3×3 kernels and a stride of 1 and was followed by batch normalization, ReLU activation, and dropout. These layers were followed by a 1×1 convolutional layer with 32 filters and a final 1×1 convolutional layer with seven filters. The final layer produced one logit for each of the six SV fusion classes (“++”, “+−”, “−+”, “−−”, “++/−−”, and “+−/−+”) and the negative class. We applied L2 regularization to all convolutional layers.

We trained the FCN using stochastic gradient descent with Nesterov momentum and categorical focal loss. For hyperparameter tuning, we randomly sampled 10% of the training set and used the Hyperband tuner in the Keras Tuner package (v1.4.7). We selected the number of filters, dropout rates, learning rates, and regularization strengths based on performance on the validation set. After selecting the hyperparameters, we retrained the FCN on the full training set. We implemented the model using the Keras API in TensorFlow (v2.16.1).

During inference, we divided large Hi-C matrices into 2048×2048 submatrices. We retained a submatrix for FCN prediction only if at least one 21×21 window with its center anywhere inside the submatrix contained at least 10 nonzero entries, including four that formed a contiguous 2×2 block. For intra-chromosomal submatrices, we divided each contact frequency by the average contact frequency at the same genomic separation. We then applied local min–max scaling to both intra- and inter-chromosomal submatrices, using the minimum and maximum values within a 21×21 window centered on each pixel.

We converted the FCN logits to class probabilities using softmax. For each pixel, we calculated the SV probability as one minus the probability of the negative class. We retained pixels with an SV probability greater than 0.25 as candidates and passed them to the downstream CNN ensemble for SV classification.

### Implementation of the ensemble CNN models in EagleC2

EagleC2 uses an ensemble of 21 CNN models that vary in architecture and hyperparameter settings to classify candidate SVs identified by the FCN. To capture spatial features at different scales, each model receives a 31×31 Hi-C image and its central 21×21 region as inputs. Parallel convolutional branches process the two inputs independently, and the resulting features are concatenated for classification. Each model produces one logit for each of the six SV fusion classes (“++”, “+−”, “−+”, “−−”, “++/−−”, and “+−/−+”) and the negative class.

We constructed the ensemble from four base CNN architectures with different depths and convolutional designs (Supplementary Fig. 15). The simplest architecture contains two convolutional layers followed by max pooling and fully connected layers (Supplementary Fig. 15b). Two intermediate architectures each contain three convolutional blocks, with different numbers of convolutional layers and tunable kernel sizes, followed by dropout and fully connected layers (Supplementary Figs. 15c-d). The deepest architecture contains four convolutional blocks with both 3×3 and 1×1 convolutional layers, followed by optional max pooling, dropout, and fully connected layers (Supplementary Fig. 15e).

For hyperparameter tuning, we randomly sampled 10% of the training set and used the Hyperband tuner in the Keras Tuner package (v1.4.7). Across the four architectures, we tuned the number of convolutional filters, kernel sizes, the number of hidden units in the fully connected layers, dropout rates, learning rates, momentum, and the inclusion of optional batch normalization or pooling layers. We selected the 21 top-performing configurations based on validation set performance and retrained the corresponding models on the full training set.

We trained all CNN models using stochastic gradient descent with categorical cross-entropy loss. We used early stopping and adaptive learning-rate reduction to improve training efficiency and reduce overfitting. During inference, we averaged the logits across the 21 models and applied softmax to obtain class probabilities (Supplementary Fig. 15a).

We implemented the ensemble using the Keras API in TensorFlow (v2.16.1).

### Combining SV predictions from multiple resolutions

We applied EagleC2 at multiple resolutions to detect SVs across a range of scales. At each scan resolution, the FCN identified candidate SV regions across the genome, and the ensemble CNN models classified the candidates. For SVs detected at coarser resolutions, we used the ensemble to search locally for more precise breakpoint coordinates at progressively finer resolutions. At each step, we updated the breakpoint coordinates if the highest probability for the originally predicted fusion class exceeded the refinement threshold. For example, when using contact maps at 50 kb, 10 kb, and 5 kb, we first searched at 10 kb for the breakpoints of an SV detected at 50 kb. If the probability at 10 kb exceeded 0.15, we updated the coordinates and continued refinement at 5 kb. If the 10-kb search failed, we retained the 50-kb coordinates. If the subsequent 5-kb search failed, we retained the 10-kb coordinates. We merged the resulting calls into a non-redundant SV set.

For each SV, EagleC2 reports the final breakpoint coordinates and the resolution at which they were determined (the fine-mapped resolution), as well as the original detection resolution and the probabilities for the six SV fusion classes at that resolution. The output also includes the FCN score, the number of bad bins near each breakpoint, and whether each breakpoint lies near a chromosome boundary. At each resolution where the genome-wide scan detected the same SV or local breakpoint refinement passed the refinement threshold, EagleC2 reports the highest probability for the predicted fusion class. We refer to this value as the support probability at that resolution.

We applied additional filters for the analyses in Figs. 3–5.

1. For Fig. 3, we retained SVs fine-mapped at 5 kb or finer if they had a support probability of at least 0.5 at one or more resolutions of 5 kb or finer. For SVs fine-mapped at coarser resolutions, we required a support probability of at least 0.95 at five or more distinct resolutions.
2. For Fig. 4, we retained SVs fine-mapped at 1 kb or finer if they had a support probability of at least 0.5 at one or more resolutions of 1 kb or finer. For SVs fine-mapped at coarser resolutions, we required a support probability of at least 0.5 at three or more distinct resolutions. We retained intra-chromosomal SVs only if their breakpoints were more than 5 kb apart.
3. For Fig. 5, we retained reciprocal SVs (“++/−−” or “+−/−+”) if their support probability was at least 0.8 at any resolution. For non-reciprocal SVs fine-mapped at 200 bp or finer, we required a support probability of at least 0.85 at one or more resolutions of 200 bp or finer. For non-reciprocal SVs fine-mapped at coarser resolutions, we required a support probability of at least 0.85 at two or more distinct resolutions or at least 0.99999 at any one resolution. For non-reciprocal intra-chromosomal SVs, we also required the breakpoints to be more than 10 bins apart at the fine-mapped resolution.

### Breakpoint localization error analysis

For the analysis in Fig. 2, we used a reference set of 69 SVs in MCF-7 cells that were supported by both short-read and nanopore WGS and showed the expected contact patterns in all five chromatin interaction assays (Supplementary Data 4). At each sequencing depth, we evaluated the reference SVs using the EagleC2 ensemble CNN models at nine resolutions (50 bp, 100 bp, 200 bp, 500 bp, 1 kb, 2 kb, 5 kb, 10 kb, and 25 kb). At each resolution, we performed a local search for each reference SV, allowing each predicted breakpoint to vary by up to three bins from its reference position. For each assay and sequencing depth, we selected the predicted breakpoint pair for each SV at the finest resolution at which the SV was correctly classified with a prediction probability of at least 0.3. We calculated the localization error as the mean of the absolute distances, in base pairs, between each predicted breakpoint and its corresponding breakpoint in the reference SV.

For Fig. 5, we used the same metric for Hi-C predictions that matched an SV in the Platinum Pedigree reference set. If a prediction matched multiple reference SVs, we retained the smallest localization error. We summarized the errors by the distance between the predicted breakpoints.

### Overlap analysis of SV sets

We considered two SV calls to match if they involved the same chromosome pair and each breakpoint was within a specified distance of its counterpart.

For the benchmark in Fig. 3, we compared the SVs detected by each Hi-C-based method with the reference SV sets using breakpoint-matching tolerances of 100 kb, 10 kb, and 2 kb (Figs. 3b–d, respectively).

For Fig. 4, we compared EagleC2 predictions with the short-read and nanopore WGS reference sets. For intra-chromosomal SVs, we set the breakpoint-matching tolerance to min(0.2*L*, 2*R*), where L is the genomic distance between the two breakpoints predicted by EagleC2 and R is the finest Hi-C bin size at which the SV was detected. For inter-chromosomal SVs, we used a tolerance of 2R. When comparing the short-read and nanopore WGS reference sets directly, we used a fixed tolerance of 1 kb.

For Fig. 5, we compared EagleC2 predictions with the Platinum Pedigree reference SV set for NA12878. Since this reference set contained only intra-chromosomal SVs, we set the breakpoint-matching tolerance to min(0.2*L*, 20*kb*), where L is the genomic distance between the two breakpoints of the reference SV.

### Pileup analysis of SVs using Hi-C data

To examine the contact patterns of EagleC2-only SVs without WGS read support, we performed pileup analysis using raw contact maps from the HCC1954 Arima Hi-C dataset (Fig. 4f and Supplementary Fig. 6). We grouped SVs according to their finest detection resolutions (500 bp–1 kb, 2–25 kb, and 50–250 kb) and generated pileup maps at 1 kb, 25 kb, and 250 kb, respectively.

For each SV, we extracted a 31×31 submatrix centered on its breakpoint pair at the corresponding resolution. For intra-chromosomal SVs, we divided each matrix entry by the average contact frequency at the same genomic separation. We then applied min–max scaling to each submatrix. For each resolution group and each of the four non-reciprocal fusion orientations (“++”, “+−“, “−+”, and “−−”), we averaged the submatrices pixel by pixel and visualized the resulting contact pattern as a heatmap.

### Assessment of WGS read support for EagleC2 predictions

We used short-read and long-read (nanopore and HiFi) WGS alignments in BAM format to assess read support for SVs predicted by EagleC2. For each SV, we examined read alignments within a one-bin window around each predicted breakpoint, with the bin size determined by the resolution at which the SV was detected.

For short-read WGS, we considered three types of evidence: discordant read pairs, split reads, and CIGAR-encoded deletions. A discordant read pair was considered supportive if one read overlapped one breakpoint window and its mate mapped within the other. For intra-chromosomal SVs, we identified discordant read pairs based on read orientations and library-specific insert-size thresholds. We also included split reads and deletions recorded in the CIGAR strings that supported the predicted junction.

For long-read WGS, we considered a read to support an SV if one alignment overlapped one breakpoint window and a supplementary alignment recorded in the SA tag started or ended within the other window. We also included insertions and deletions recorded in the CIGAR strings if they matched the predicted breakpoints.

For each SV, we counted each supporting short-read fragment or long read only once per BAM file. We processed all BAM files using the pysam Python package (v0.24.1; https://pypi.org/project/pysam/).

### Clustering of single glioblastoma cells based on SV-associated contact signals

We first applied EagleC2 to a pseudo-bulk Hi-C map generated by merging contact matrices from all single cells to obtain a reference set of SVs. We then quantified the contact signals associated with each reference SV in each single cell.

For intra-chromosomal SVs, we extracted 10×10 submatrices centered on the SV breakpoints from raw contact maps at 100-kb resolution and divided each matrix entry by the average contact frequency at the same genomic separation. For inter-chromosomal SVs, we extracted submatrices in the same way at 250-kb resolution and divided each matrix entry by the average contact frequency between the corresponding chromosome pair. For each SV in each cell, we summed the normalized values in the submatrix to obtain a single feature value.

We used the resulting cell-by-SV feature matrix as input to Scanpy (v1.10.3)^51^ for cell clustering and UMAP projection. We clipped the feature values at the 99.95th percentile, applied a log1p transformation, and standardized the values for each SV across cells using scanpy.pp.scale, with the scaled values clipped to [−6, 6]. We performed principal component analysis (PCA) to obtain 35 principal components and used the first eight to construct a neighborhood graph with scanpy.pp.neighbors. We then clustered cells using the Leiden algorithm (scanpy.tl.leiden) with a resolution parameter of 0.3 and generated the UMAP projection using scanpy.tl.umap.

## Data availability

This study did not generate new primary datasets. The publicly available datasets used to train and benchmark EagleC2 are summarized in Supplementary Data 1, 3, and 7. The Platinum Pedigree reference SV set for NA12878 and the single-cell Hi-C dataset from glioblastoma cells were obtained from Kronenberg et al.^24^ and Chang et al.^35^, respectively. The 50-bp mappability track for hg38 used in the breakpoint analysis was obtained from Zenodo (https://zenodo.org/records/5521424). Processed data generated in this study, including the curated SV set used to generate training, validation, and test samples, WGS-derived SV sets used for benchmarking, and SVs detected by EagleC2 in GM12878 cells, are provided as Supplementary Data 2, 4–6.

## Code availability

The EagleC2 source code is publicly available on GitHub (https://github.com/XiaoTaoWang/EagleC2).

## Acknowledgements

This work was supported by the National Natural Science Foundation of China (Nos. 32470698 and 32670891), the National Key Research and Development Program of China (No. 2022YFC2703400), and Shanghai Frontiers Science Research Center of Reproduction and Development.

## Author contributions

X.W. conceived the project. X.W. and F.X. compiled the training datasets, implemented the EagleC2 framework, and led the data analysis. D.S., L.J., and F.L. helped test the EagleC2 package. Y.L. helped collect the benchmark datasets. X.W. and F.X. wrote the manuscript with input from the other authors.

## Competing interests

The authors declare no competing interests.

## Notes

https://github.com/XiaoTaoWang/EagleC2

### Competing Interest Statement

The authors have declared no competing interest.

