## Supplementary Information for "EagleC2 enables genome-wide detection of subkilobase structural variations from chromatin interaction data"

---

[1] Institute of Reproduction and Development, Shanghai Key Laboratory of Reproduction and Development, Obstetrics and Gynecology Hospital, Fudan University, Shanghai, China.

[2] Shanghai Key Laboratory of Female Reproductive Endocrine Related Diseases, Shanghai, China.

[#] Correspondence: wangxiaotao@fudan.edu.cn

### Supplementary Figures and Tables


**Supplementary Figure 1. Schematic Hi-C contact patterns for different SV fusion orientations.**

**Supplementary Figure 2. Resolution dependence of SV-associated Hi-C contact patterns.**

**Supplementary Figure 3. Classification performance of the EagleC and EagleC2 ensemble models.**

**Supplementary Figure 4. Breakpoint localization errors across chromatin interaction assays and sequencing depths.**

**Supplementary Figure 5. Examples of EagleC2-only SVs supported by WGS reads.**

**Supplementary Figure 6. Aggregate Hi-C contact maps of EagleC2-only SVs without WGS read support.**

**Supplementary Figure 7. Breakpoint features of EagleC2-only SVs.**

**Supplementary Figure 8. Examples of subkilobase germline SVs missed by EagleC2.**

**Supplementary Figure 9. Additional examples of EagleC2 predictions corresponding to germline insertions.**

**Supplementary Figure 10. Characteristics of EagleC2-only SVs in GM12878.**

**Supplementary Figure 11. ecDNA heterogeneity in glioblastoma cells before and after erlotinib treatment.**

**Supplementary Figure 12. Examples of cluster-specific SVs in glioblastoma cells.**

**Supplementary Figure 13. Examples of hard negatives from cancer Hi-C data.**

**Supplementary Figure 14. Architecture of the EagleC2 fully convolutional network for SV candidate detection.**

**Supplementary Figure 15. Architecture of the EagleC2 CNN ensemble for SV classification.**

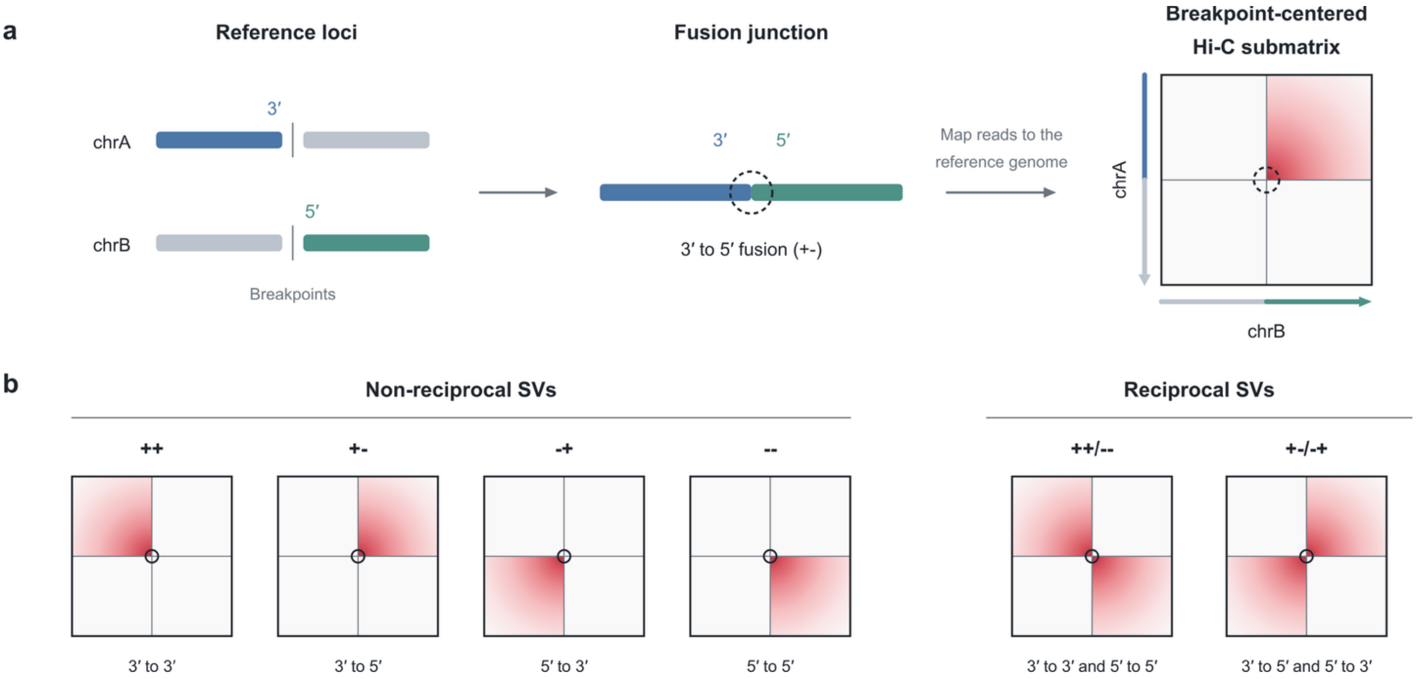


**Supplementary Figure 1. Schematic Hi-C contact patterns for different SV fusion orientations.**

**a,** Formation of an SV-associated interaction block. The 3′ end of a fragment from chromosome A joins the 5′ end of a fragment from chromosome B, forming a +− junction. When Hi-C reads are mapped to the reference genome, enriched contacts between the joined fragments appear in the upper-right quadrant of the breakpoint-centered submatrix. Dashed circles mark the fusion junction and its corresponding position in the contact map.

**b,** Expected Hi-C contact patterns for four non-reciprocal (++, +−, −+, and −−) and two reciprocal (++/−− and +−/−+) SV classes. The + and − signs denote 3′ and 5′ fragment ends, respectively. Non-reciprocal fusions produce an enriched interaction block in one quadrant, whereas reciprocal fusions produce blocks in two opposite quadrants. Black circles mark the breakpoint pairs.

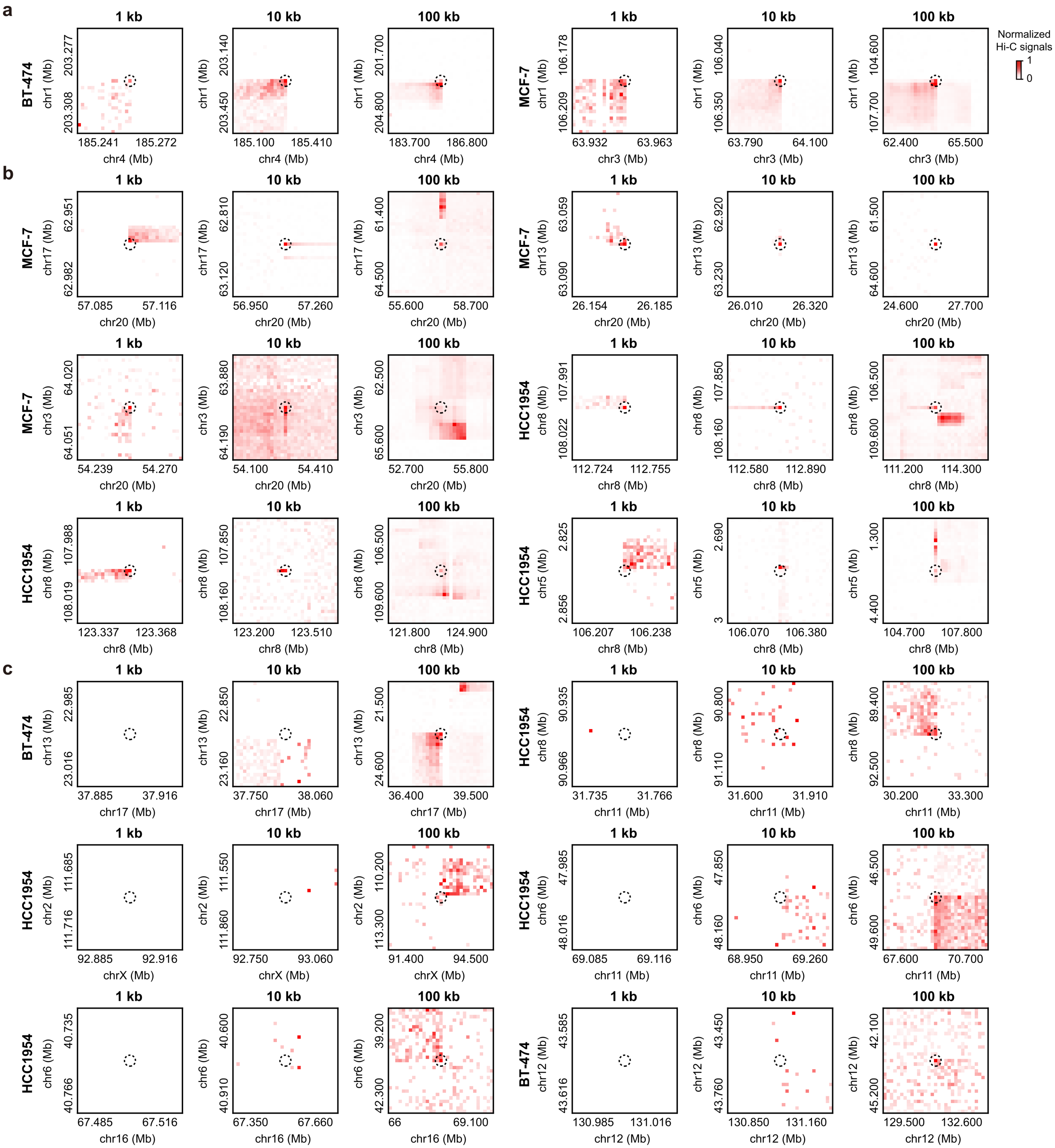


**Supplementary Figure 2. Resolution dependence of SV-associated Hi-C contact patterns.**

Hi-C contact maps show examples of SVs in BT-474, HCC1954, and MCF-7 cells. Each set of three maps shows the same SV at 1-kb, 10-kb, and 100-kb resolutions. Black dashed circles mark the breakpoint pairs.

**a,** SVs with recognizable interaction patterns at all three resolutions.

**b,** SVs whose interaction patterns are recognizable at 1 kb and become difficult to distinguish from the background at 10 or 100 kb.

**c,** SVs whose interaction patterns are recognizable at 100 kb and are difficult to distinguish from the background at 1 and 10 kb.

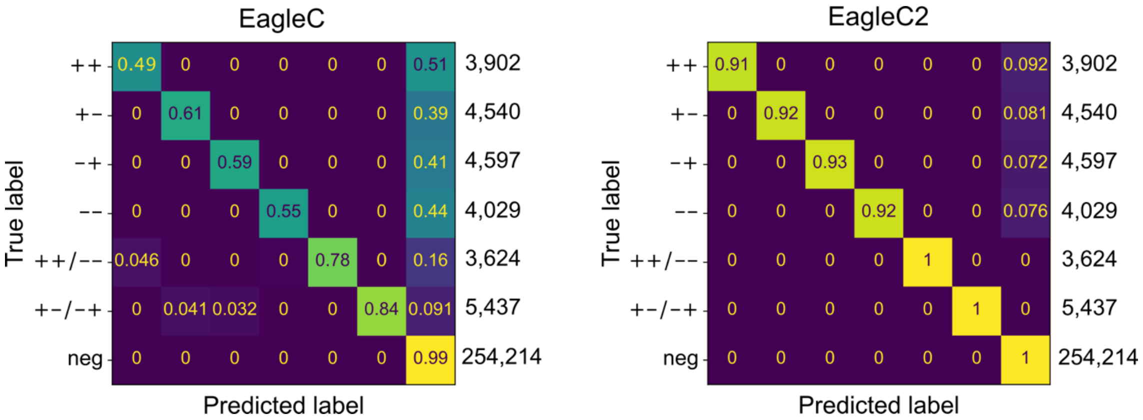


**Supplementary Figure 3. Classification performance of the EagleC and EagleC2 ensemble models.**

Row-normalized confusion matrices for EagleC (left) and EagleC2 (right) on the same independent test set of 280,343 Hi-C image patches, including 26,129 patches centered on known SV breakpoints and 254,214 negative patches. Rows show true labels, and columns show predicted labels in the same class order. Each cell shows the fraction of patches in a given true class assigned to the corresponding predicted class. Numbers to the right of each matrix indicate the number of test patches in each true class. The label “neg” denotes the negative class.

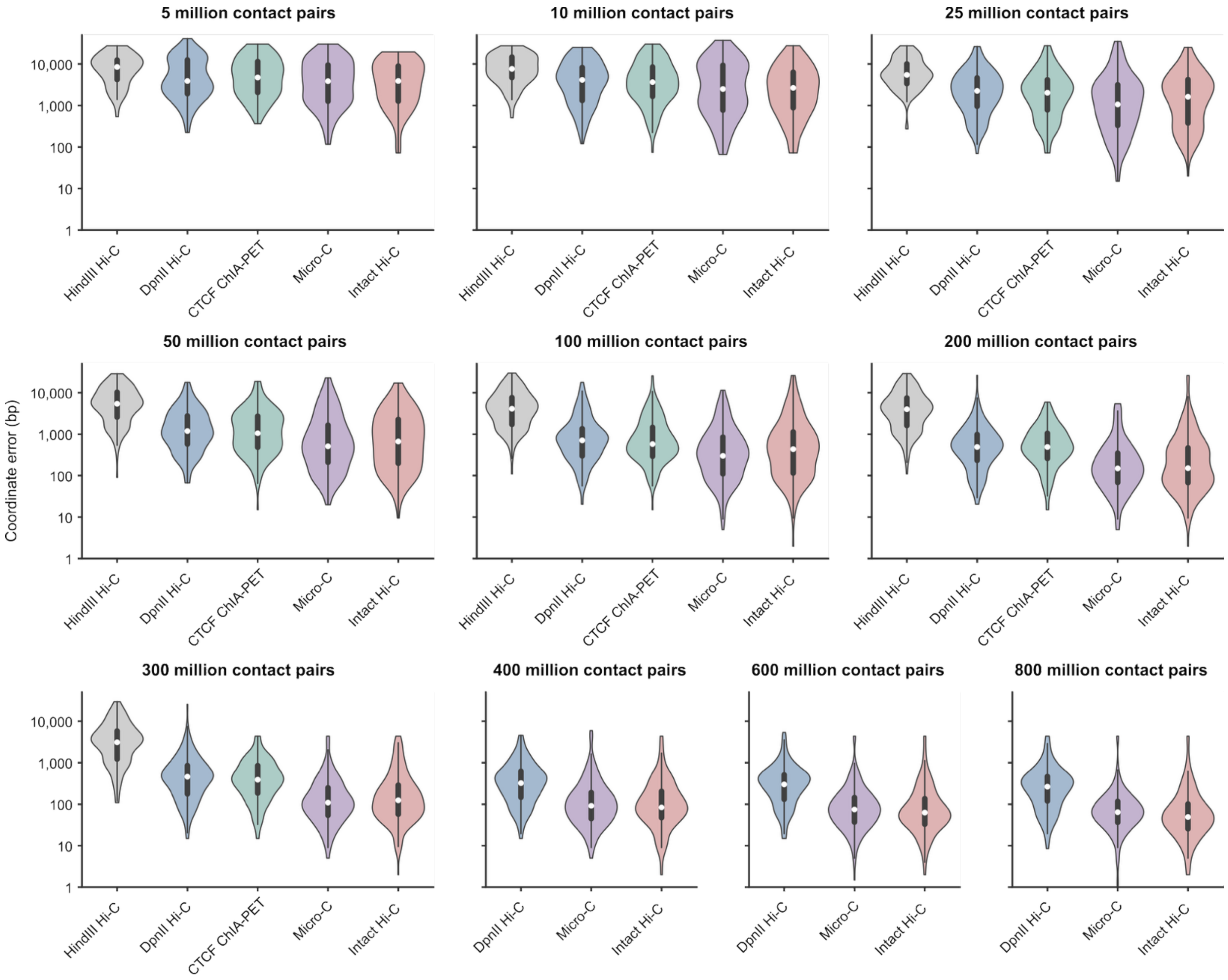



**Supplementary Figure 4. Breakpoint localization errors across chromatin interaction assays and sequencing depths.**

Violin plots showing the distributions of breakpoint localization errors for reference SVs detected in MCF-7 cells at ten sequencing depths ranging from 5 million to 800 million valid contact pairs. All five assays are shown at depths up to 300 million contact pairs. DpnII in situ Hi-C, Micro-C, and intact Hi-C are shown at 400 million, 600 million, and 800 million contact pairs. Errors are plotted in base pairs on a logarithmic scale. White dots and thick bars indicate medians and interquartile ranges, respectively.

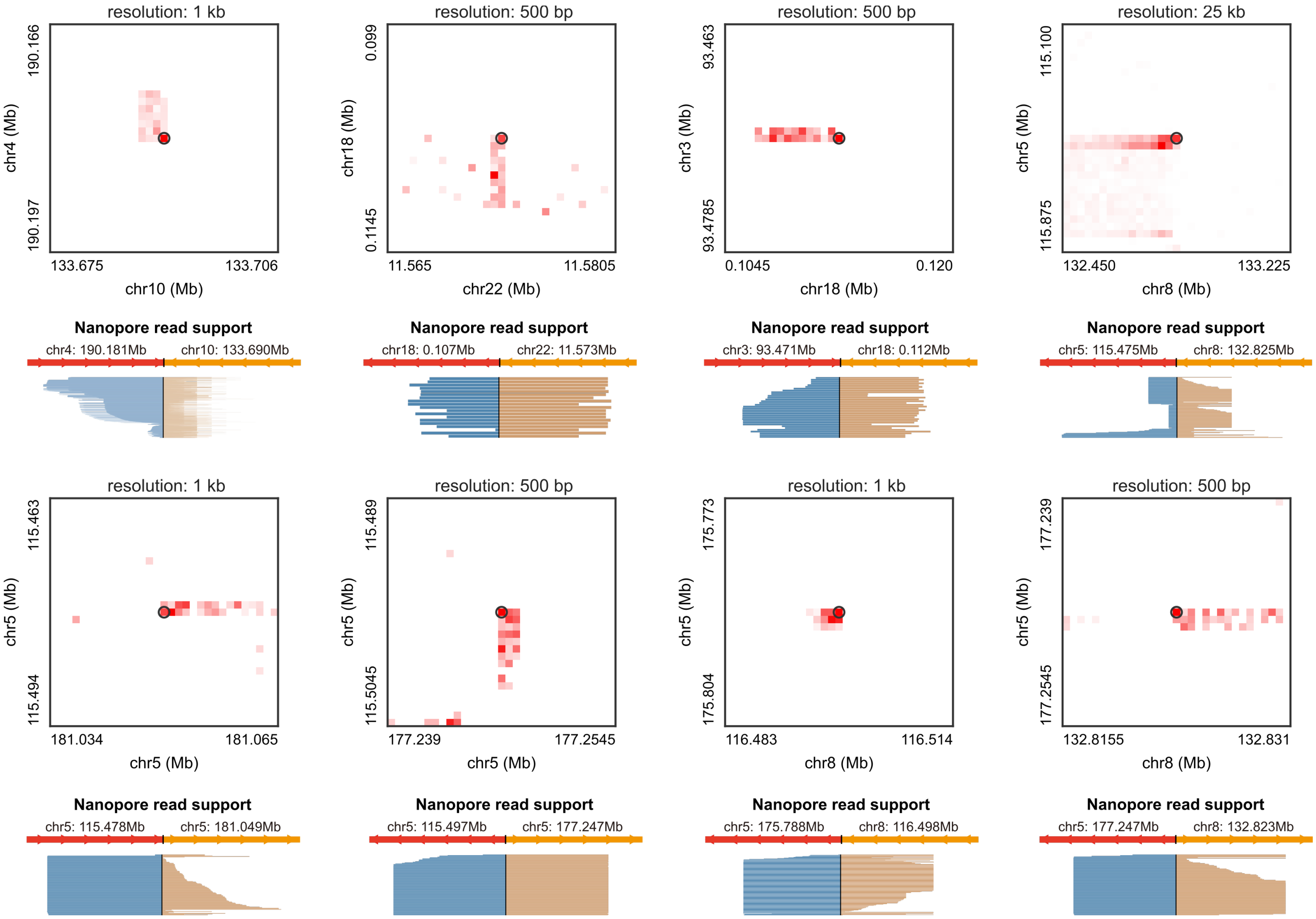



**Supplementary Figure 5. Examples of EagleC2-only SVs supported by WGS reads.**

Each SV was detected by EagleC2 in HCC1954 Arima Hi-C data and was absent from all WGS SV call sets examined. Black circles mark the predicted breakpoint pairs, and the resolution is indicated above each Hi-C contact map. Nanopore sequencing read alignments spanning the corresponding junction are shown below each map, with the genomic coordinates of the two joined loci indicated above the alignments.

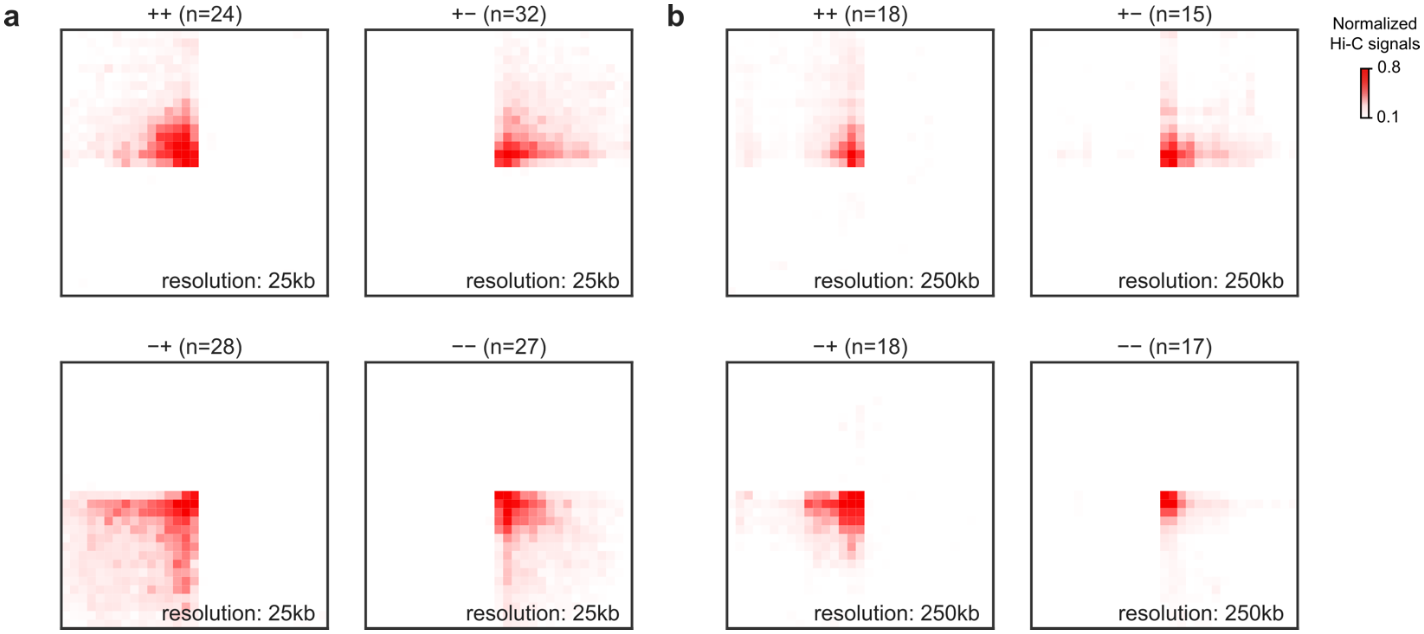


**Supplementary Figure 6. Aggregate Hi-C contact maps of EagleC2-only SVs without WGS read support.**

Hi-C contact maps from the HCC1954 Arima dataset were centered on the predicted breakpoint pairs and aggregated separately for each of the four non-reciprocal fusion orientations (++, +−, −+, and −−). The number of SVs contributing to each map is indicated in parentheses.

**a,** Aggregate maps displayed at 25-kb resolution for SVs whose finest detection resolution was 2, 5, 10, or 25 kb.

**b,** Aggregate maps displayed at 250-kb resolution for SVs whose finest detection resolution was 50, 100, or 250 kb.

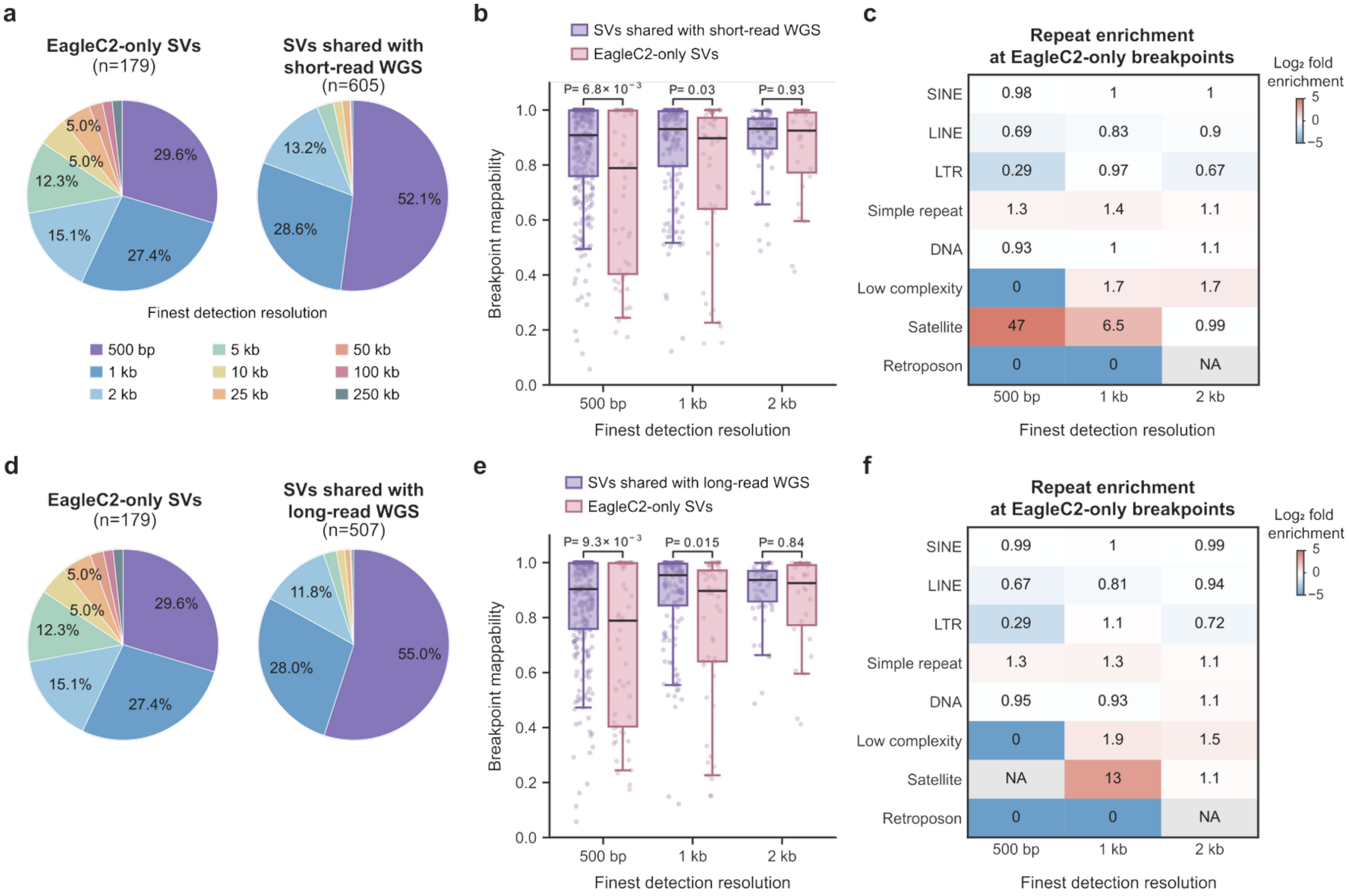



**Supplementary Figure 7. Breakpoint features of EagleC2-only SVs.**

Both comparisons use the same 179 EagleC2-only SVs from HCC1954 supported by at least two WGS reads.

**a–c**, Comparison with EagleC2 SVs shared with the short-read WGS call set (n = 605). Panels show distributions of finest detection resolutions (**a**), breakpoint mappability for SVs with finest detection resolutions of 500 bp, 1 kb, and 2 kb (**b**), and DNA repeat enrichment at breakpoints of EagleC2-only SVs relative to those of SVs shared with short-read WGS (**c**).

**d–f**, The same analyses using EagleC2 SVs shared with the long-read WGS call set (n = 507) as the comparison group.

In panels **b** and **e**, the center line indicates the median, the box limits represent the upper and lower quartiles, and the whiskers extend to 1.5 times the interquartile range. P values were calculated using the Mann–Whitney U test. In panels **c** and **f**, numbers show fold enrichment, and colors show $\log_2$ fold enrichment.

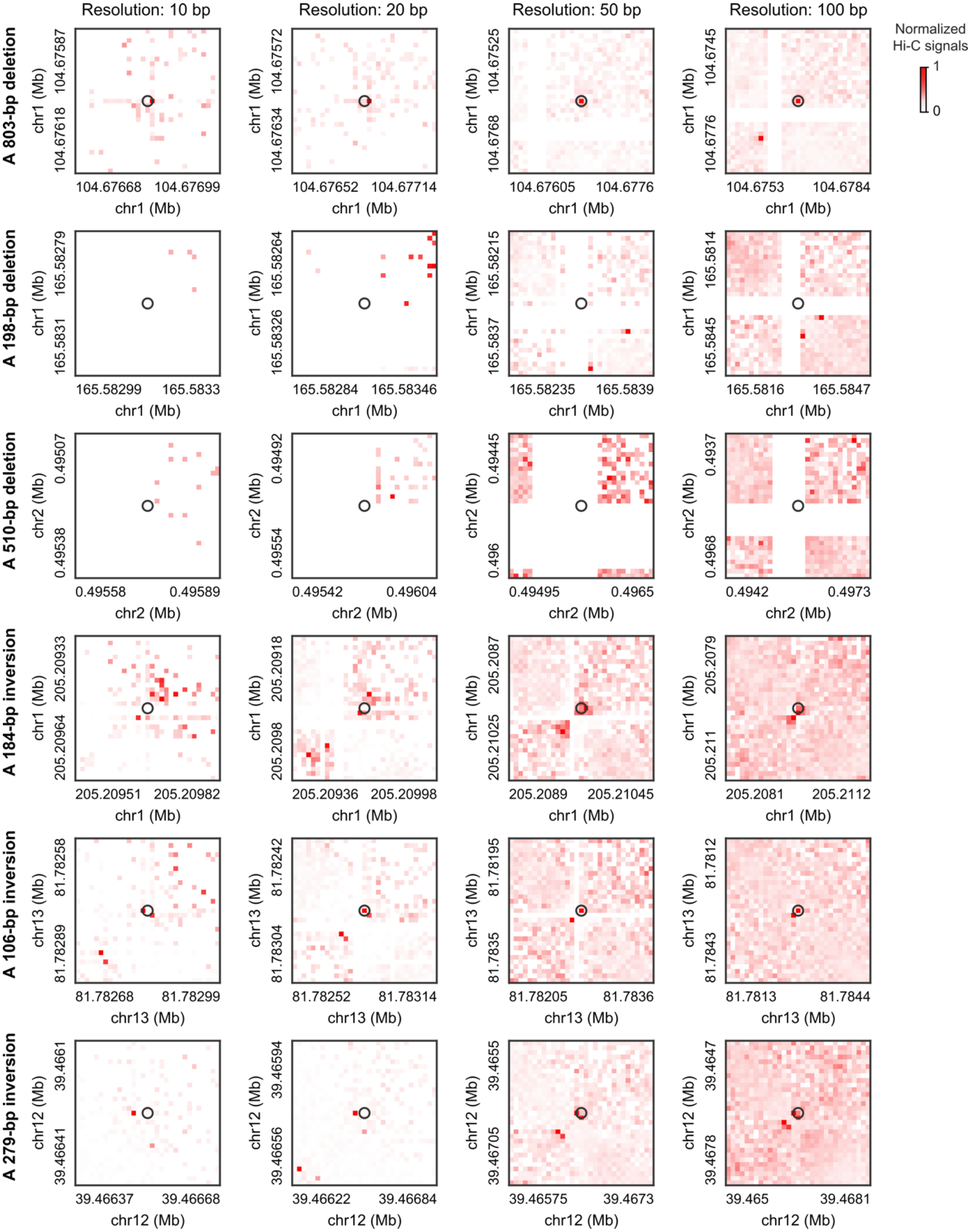


**Supplementary Figure 8. Examples of subkilobase germline SVs missed by EagleC2.**

Contact maps from GM12878 intact Hi-C data are shown for six SVs from the Platinum Pedigree benchmark. Each row shows the same SV at 10-bp, 20-bp, 50-bp, and 100-bp resolutions from left to right. Black circles mark the reference breakpoint pairs.

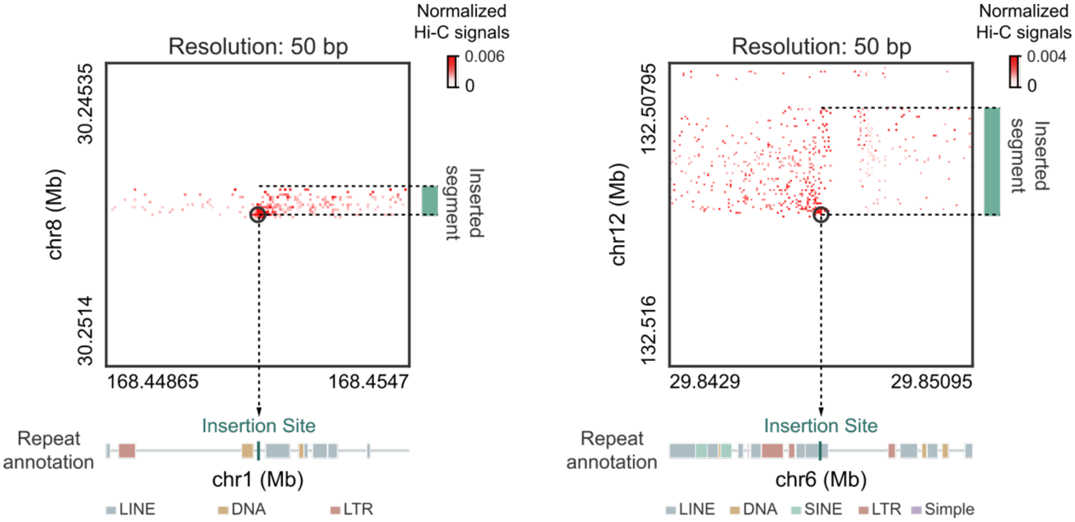


**Supplementary Figure 9. Additional examples of EagleC2 predictions corresponding to germline insertions.**

Contact maps from GM12878 intact Hi-C data are shown at 50-bp resolution. Black circles mark the predicted breakpoint pairs, and green bars indicate the inserted segments. Dashed arrows point to the insertion sites on the repeat annotation tracks below the maps.

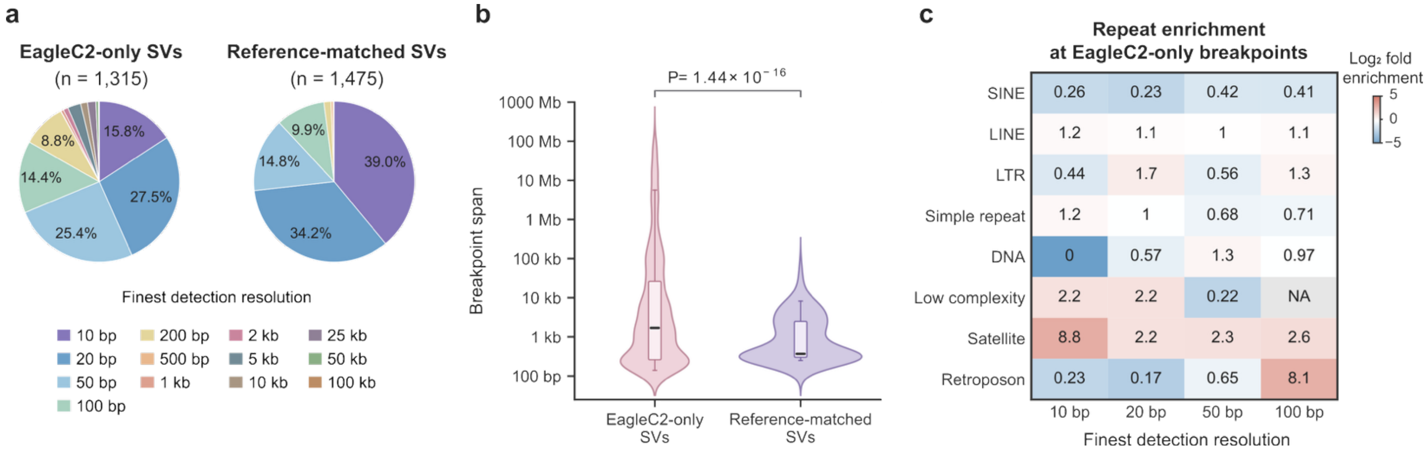


**Supplementary Figure 10. Characteristics of EagleC2-only SVs in GM12878.**

**a**, Distributions of finest detection resolutions for EagleC2-only SVs (n = 1,315) and EagleC2 predictions matched to the Platinum Pedigree benchmark (n = 1,475).

**b**, Violin plots comparing breakpoint spans between EagleC2-only and reference-matched SVs. In the inset box plots, the center line indicates the median, the box limits represent the upper and lower quartiles, and the whiskers extend to 1.5 times the interquartile range. The P value was calculated using the Mann–Whitney U test.

**c,** Enrichment of DNA repeat annotations at EagleC2-only breakpoints relative to reference-matched breakpoints, grouped by finest detection resolution. Numbers show fold enrichment, and colors show $\log_2$ fold enrichment.

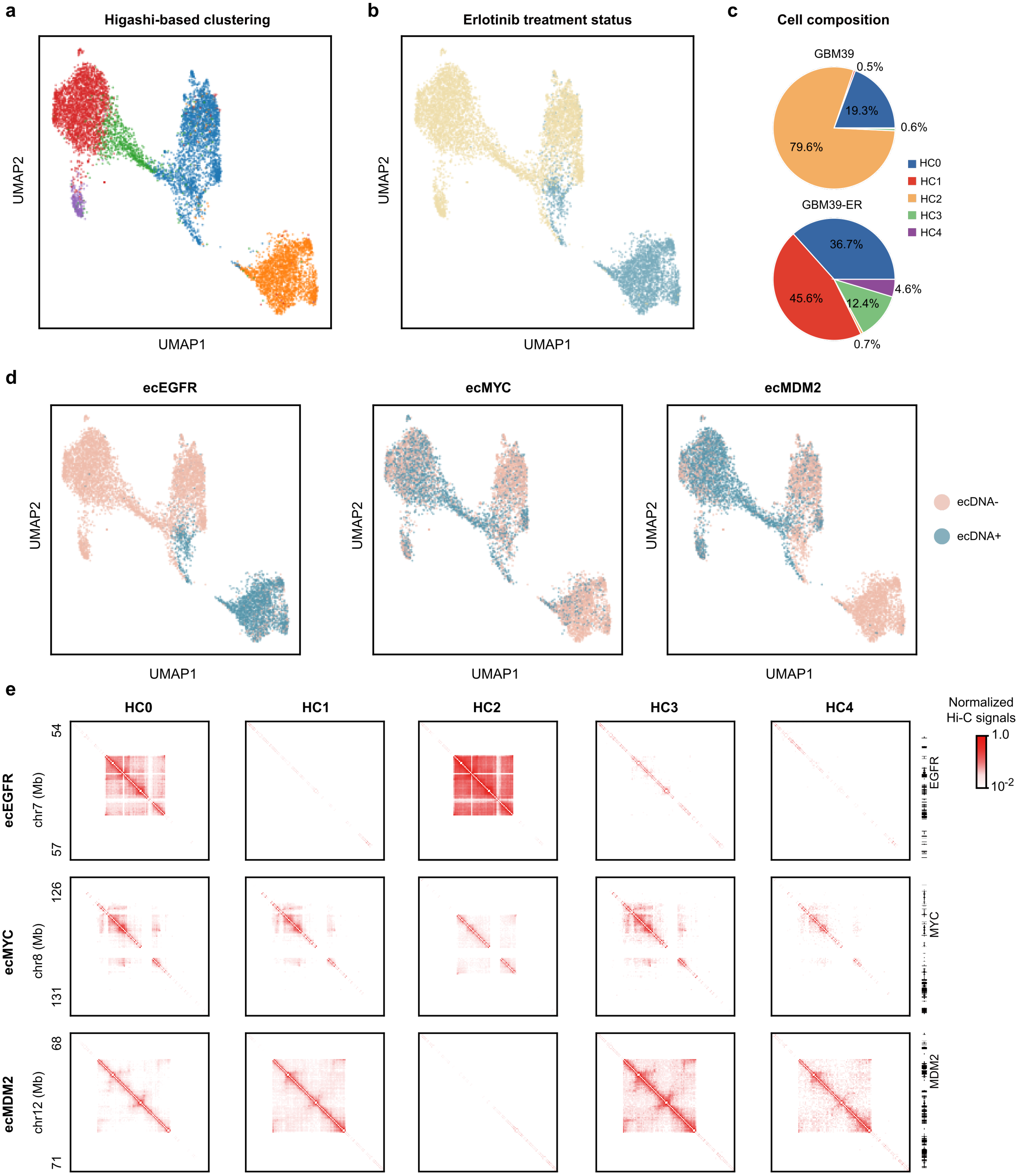



**Supplementary Figure 11. ecDNA heterogeneity in glioblastoma cells before and after erlotinib treatment.**

Cluster labels (HC0–HC4) were obtained from the original droplet-based single-cell Hi-C study (PMID: 39424717).

**a**, UMAP projection of glioblastoma cells based on intra-chromosomal contacts computed using Higashi, colored by the original cluster labels.

**b**, The same UMAP projection colored by treatment condition, with GBM39 representing cells before erlotinib treatment and GBM39-ER representing cells after treatment.

**c**, Pie charts showing the proportions of cells assigned to each cluster in GBM39 and GBM39-ER.

**d**, UMAP projections showing cells classified as positive or negative for each of three extrachromosomal DNA (ecDNA) species (ecEGFR, ecMYC, and ecMDM2).

**e**, Hi-C contact maps at loci corresponding to the three ecDNA species across clusters HC0–HC4. Maps are shown at 25-kb resolution.

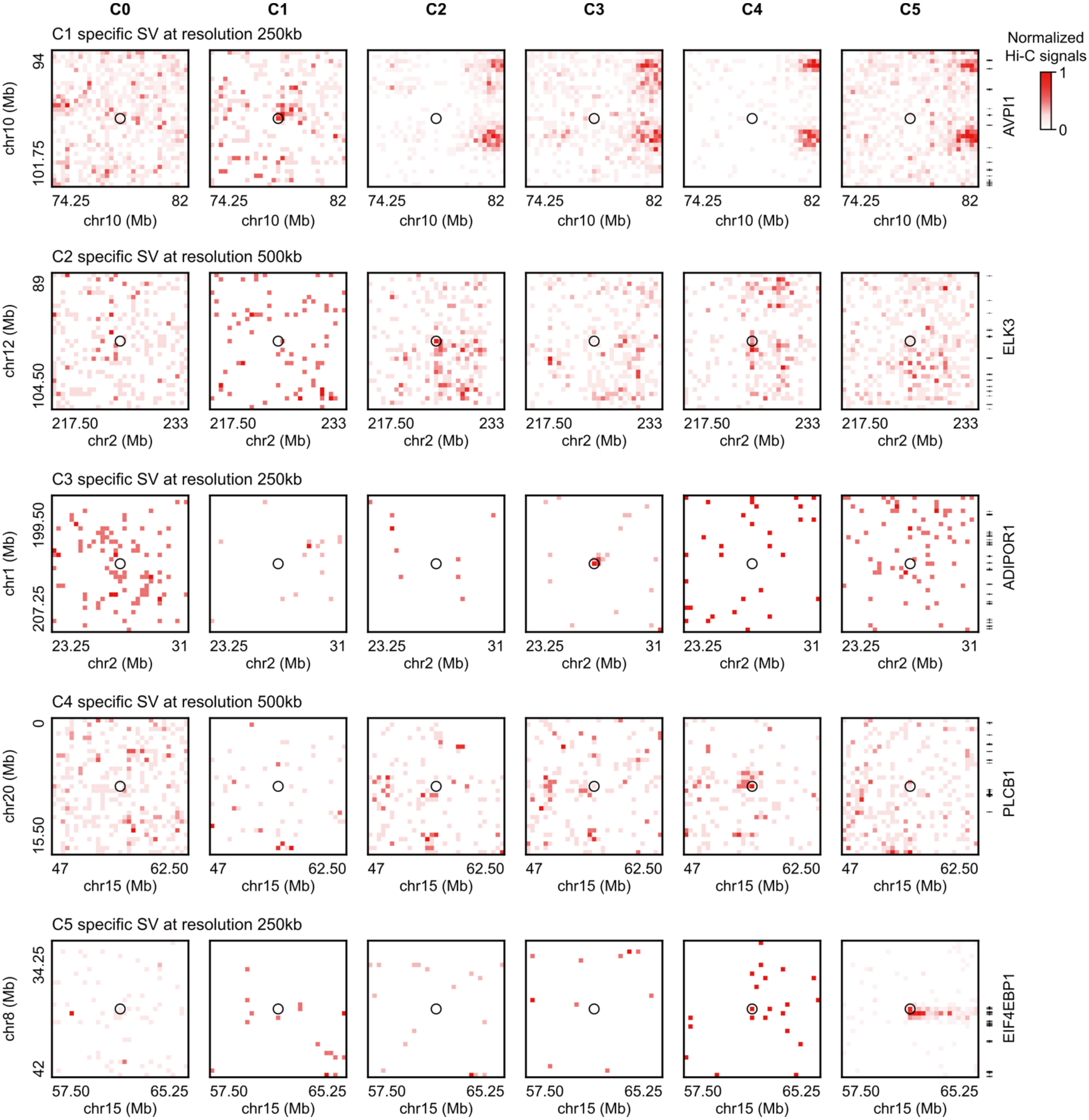


**Supplementary Figure 12. Examples of cluster-specific SVs in glioblastoma cells.**

Each row shows Hi-C contact maps centered on the breakpoints of an SV specific to one of clusters C1–C5, with maps shown across all six EagleC2-defined clusters (C0–C5). Black circles mark the breakpoint pairs. Genes near the breakpoints are labeled to the right of each row.

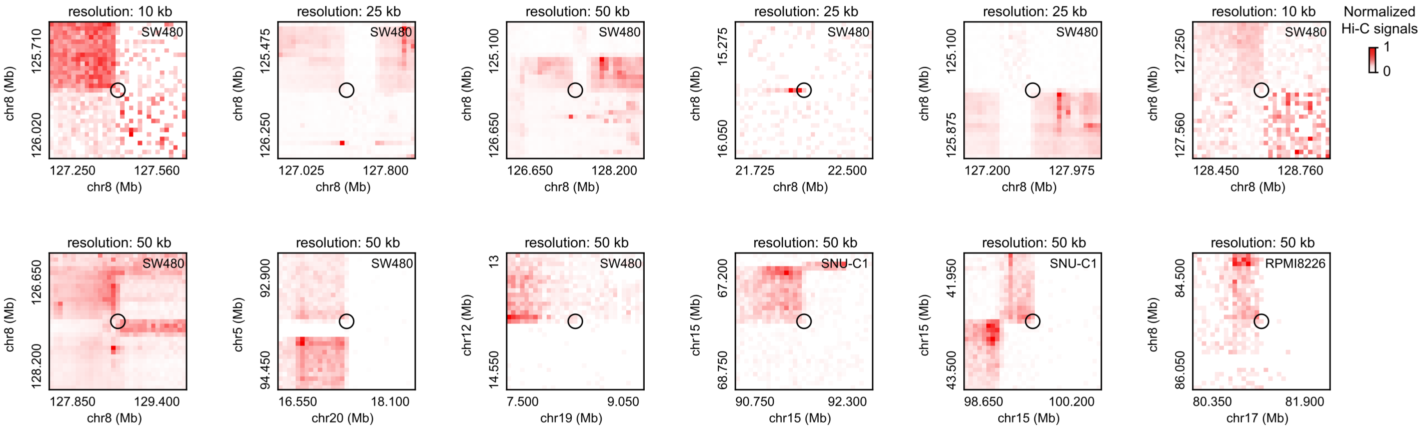


**Supplementary Figure 13. Examples of hard negatives from cancer Hi-C data.**

The maps show high-scoring FCN candidates selected as hard negatives based on manual review of their Hi-C contact patterns and the absence of read support in matched WGS data. Black circles mark the candidate breakpoint pairs.

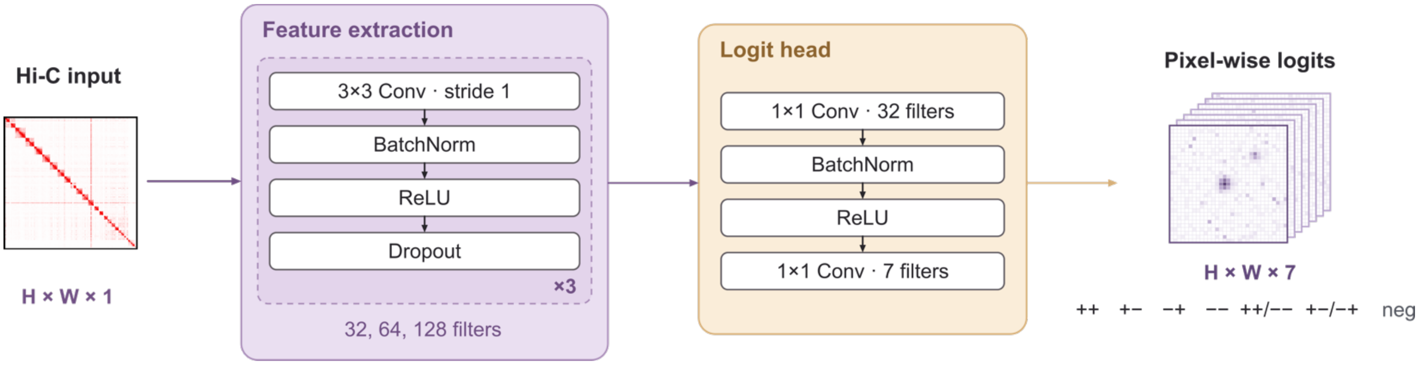


**Supplementary Figure 14. Architecture of the EagleC2 fully convolutional network for SV candidate detection.**

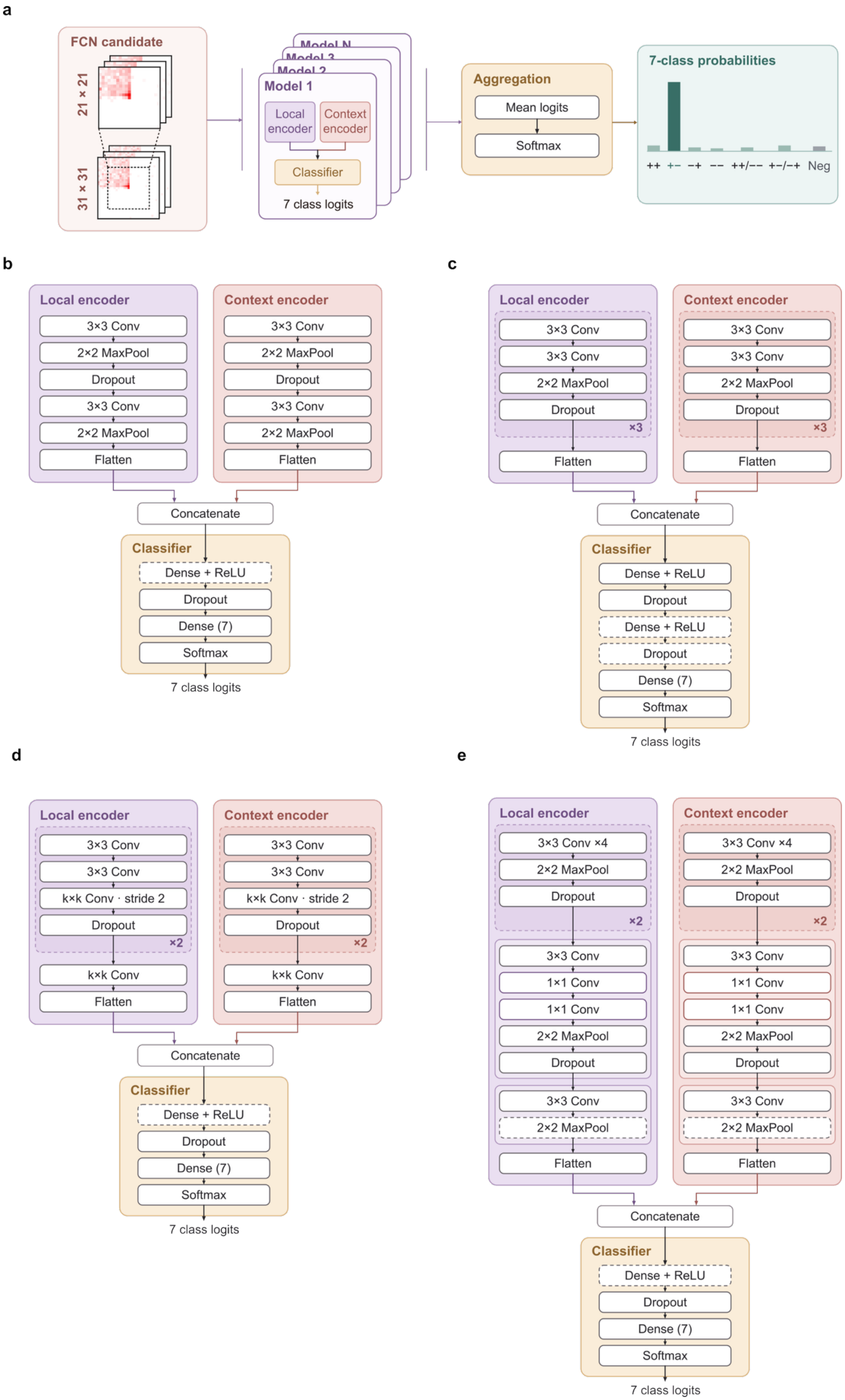

a
FCN candidate
21 × 21
31 × 31
Model N
Model 3
Model 2
Model 1
Local encoder
Context encoder
Classifier
7 class logits
Aggregation
Mean logits
Softmax
7-class probabilities
++
+−
−+
−−
++/−−
+−/−+
Neg
b
Local encoder
3×3 Conv
2×2 MaxPool
Dropout
3×3 Conv
2×2 MaxPool
Flatten
Context encoder
3×3 Conv
2×2 MaxPool
Dropout
3×3 Conv
2×2 MaxPool
Flatten
Concatenate
Classifier
Dense + ReLU
Dropout
Dense (7)
Softmax
7 class logits
c
Local encoder
3×3 Conv
3×3 Conv
2×2 MaxPool
Dropout
×3
Flatten
Context encoder
3×3 Conv
3×3 Conv
2×2 MaxPool
Dropout
×3
Flatten
Concatenate
Classifier
Dense + ReLU
Dropout
Dense + ReLU
Dropout
Dense (7)
Softmax
7 class logits
d
Local encoder
3×3 Conv
3×3 Conv
k×k Conv · stride 2
Dropout
×2
k×k Conv
Flatten
Context encoder
3×3 Conv
3×3 Conv
k×k Conv · stride 2
Dropout
×2
k×k Conv
Flatten
Concatenate
Classifier
Dense + ReLU
Dropout
Dense (7)
Softmax
7 class logits
e
Local encoder
3×3 Conv ×4
2×2 MaxPool
Dropout
×2
3×3 Conv
1×1 Conv
1×1 Conv
2×2 MaxPool
Dropout
3×3 Conv
2×2 MaxPool
Flatten
Context encoder
3×3 Conv ×4
2×2 MaxPool
Dropout
×2
3×3 Conv
1×1 Conv
1×1 Conv
2×2 MaxPool
Dropout
3×3 Conv
2×2 MaxPool
Flatten
Concatenate
Classifier
Dense + ReLU
Dropout
Dense (7)
Softmax
7 class logits

**Supplementary Figure 15. Architecture of the EagleC2 CNN ensemble for SV classification.**

**a**, Ensemble workflow. For each FCN candidate, each of the 21 CNN models processes the central $21 \times 21$ crop with its local encoder and the full $31 \times 31$ Hi-C patch with its context encoder. Logits are averaged across models, and softmax is applied to obtain probabilities for the six SV fusion classes and the negative class.

**b-e**, Four base CNN architectures used to construct the ensemble. Each model concatenates features from its local and context encoders before classification.
